# MERS-CoV Spike cross-linking by DPP4 dimers facilitates virus entry

**DOI:** 10.64898/2026.12.23.776464

**Authors:** Michael W. Grunst, Alicia Schäfer, Pradeep D. Uchil, Dmitriy Mazurov, Craig B. Wilen, Mia Madel Alfajaro, Wenwei Li, Walther Mothes

## Abstract

The Spike glycoproteins of various coronaviruses interact with distinct dimeric receptors to mediate attachment and entry into host cells. Previously, it was shown that severe acute respiratory syndrome coronavirus 2 (SARS-CoV-2) Spikes are cross-linked by angiotensin-converting enzyme 2 (ACE2) receptor dimers at membrane-membrane interfaces before activation for fusion. Middle East respiratory syndrome coronavirus (MERS-CoV) also utilizes a dimeric receptor, dipeptidyl peptidase 4 (DPP4). Whether MERS-CoV Spike similarly exploits dimeric DPP4-induced cross-linking on membranes to facilitate entry remains unclear. Here, we utilized cryo-electron tomography to capture MERS-CoV Spike-DPP4 complexes at membrane-membrane interfaces. Subtomogram averaging of MERS-CoV Spike-DPP4 complexes revealed that DPP4 dimers cross-link MERS-CoV Spikes, which transition into the prehairpin intermediate conformation with temperature activation. Virus-cell entry kinetics assays revealed that mutations in DPP4 that disrupt dimerization reduce the rate of virus entry. These results suggest that coronavirus Spike cross-linking by host receptor dimers is a common mechanism among betacoronaviruses that facilitates virus entry.

## Introduction

Middle East respiratory syndrome coronavirus (MERS-CoV) is a betacoronavirus of the merbecovirus subgenus that was identified from an infected patient in Saudi Arabia in 2012.^1^ As of December 2026, 2,649 human cases have been reported with 967 total deaths (36 % case fatality rate) and the most recent cases in China.^2,3^ Recurring MERS-CoV outbreaks are driven by human interactions with dromedary camels which serve as a viral reservoir,^4,5^ while human-to-human transmission of MERS-CoV occurs in healthcare settings.^6,7^ Compared to severe acute respiratory syndrome coronavirus 2 (SARS-CoV-2), another betacoronavirus of the sarbecovirus subgenus, MERS-CoV transmission rates have remained lower and more containable.^8–10^

Coronaviruses are decorated with Spike glycoproteins which bind host cell receptors to mediate viral entry. Spike proteins are homotrimers composed of two subunits, S1 and S2.^11,12^ The S1 subunit contains the receptor binding domain (RBD) which mediates attachment to host cells, while the S2 subunit contains the fusion peptide that inserts into the host cell membrane and mediates virus-cell membrane fusion.^13^ Some coronavirus Spikes, such as SARS-CoV-2 and MERS-CoV Spikes, contain a furin cleavage site at the S1/S2 boundary which is cleaved during biosynthesis or by other proteases during entry.^14–17^ S1/S2 cleavage “primes” Spikes for fusion by inducing a metastable state in which the S1 and S2 subunits remain non-covalently attached.^14,17,18^ Binding to host receptors induces conformational changes that lead to the insertion of the fusion peptides into the target membrane.^19–24^ A second proteolytic cleavage step at the S2’ site is mediated by cell surface proteases such as TMPRSS2 or cathepsins within endosomes. Proteolytic cleavage together with receptor binding facilitates the destabilization of S1/S2 contacts, refolding of S2 and subsequent shedding of S1 to pull virus and host membranes together for membrane fusion.^19–22,25,26^ The final state of the Spike protein S2 subunit is a stable 6-helix bundle known as the postfusion conformation.^11,23,27^

A major determinant of coronavirus tropism lies in the Spike-host receptor attachment step.^28^ Merbecoviruses can utilize host receptor DPP4 from diverse host species, and some bat and pangolin-derived viruses can bind human DPP4 with distinct binding modes.^29–35^ Merbecoviruses such as HKU5 have also been shown to engage ACE2 receptors from diverse mammals, such as the bat species *P. abramus,* the two mustelid species *N. vison* and *M. erminea,* and even humans.^30,36–38^ This diversity of receptor usage, structural plasticity, and the continuous emergence of MERS-CoV infections in humans underscore the need to further investigate merbecovirus interactions with host receptors.

We previously reported how dimeric ACE2 receptors cross-linked SARS-CoV-2 Spikes in membranes.^20^ This receptor cross-linking led to clustering of Spikes at membrane-membrane interfaces before Spike activation for downstream membrane fusion steps.^20,22^ Similarly, the MERS-CoV receptor, DPP4, forms a dimer in membranes.^39–41^ Here, we use cryo-electron tomography (cryoET) to investigate if dimeric receptor cross-linking of Spikes is a shared feature among betacoronaviruses utilizing distinct host receptors. We find that DPP4 dimers readily cross-link MERS-CoV Spikes in membranes, like SARS-CoV-2:ACE2 complexes.^20^ Furthermore, we find that mutations disrupting dimerization of DPP4 result in slower virus-cell fusion kinetics. Overall, our structural and functional data indicate that coronaviruses which use dimeric receptors utilize receptor-induced cross-linking as a shared feature to facilitate entry.

## Results

### Generation of DPP4_VLPs_ to study MERS-CoV Spike-DPP4 interactions in membranes

To capture MERS-CoV Spike and DPP4 interactions in membranes, we generated HIV-1 virus-like particles (VLPs) decorated with MERS-CoV Spike (Spike_VLPs_) and Murine Leukemia Virus (MLV) VLPs decorated with DPP4 (DPP4_VLPs_). VLPs presented Spikes and receptors on vesicles of more uniform size and morphology to facilitate analysis by cryoET as described previously.^20,42^ Cryo-electron tomograms revealed the surface of the DPP4_VLPs_ to be densely covered with dimeric DPP4 molecules (Figure 1A, B). We additionally found DPP4-coated extracellular vesicles in the DPP4_VLP_ preparation, which were further detected by Western blot in samples prepared without the structural proteins MLV-GagPol (Figure S1A). We next performed viral entry assays using an HIV-1 and MLV intron-regulated Gaussia-luciferase reporter to test if the VLPs contained either functional Spike or DPP4 molecules (Figure 1C, D). The Spike_VLPs_ entered receptor-expressing target cells, and entry was enhanced by overexpression of DPP4 (Figure 1C).^43,44^ In the reverse infection experiment, DPP4_VLPs_ were able to enter Spike-expressing target cells in a DPP4-dependent manner (Figure 1D). We additionally tested the co-incorporation of DPP4 with TMPRSS2, as TMPRSS2 proteolytic cleavage of MERS-CoV Spike facilitates viral entry.^45^ However, Western blots of DPP4_VLPs_ showed a reduction of DPP4 when TMPRSS2 was co-expressed during VLP production, and TMPRSS2 was not co-incorporated into DPP4_VLPs_ (Figure S1B). Overall, we found that VLPs presenting solely DPP4 were functional and sufficient to study MERS-CoV Spike-receptor interactions and activation by cryoET.

**Figure 1:**
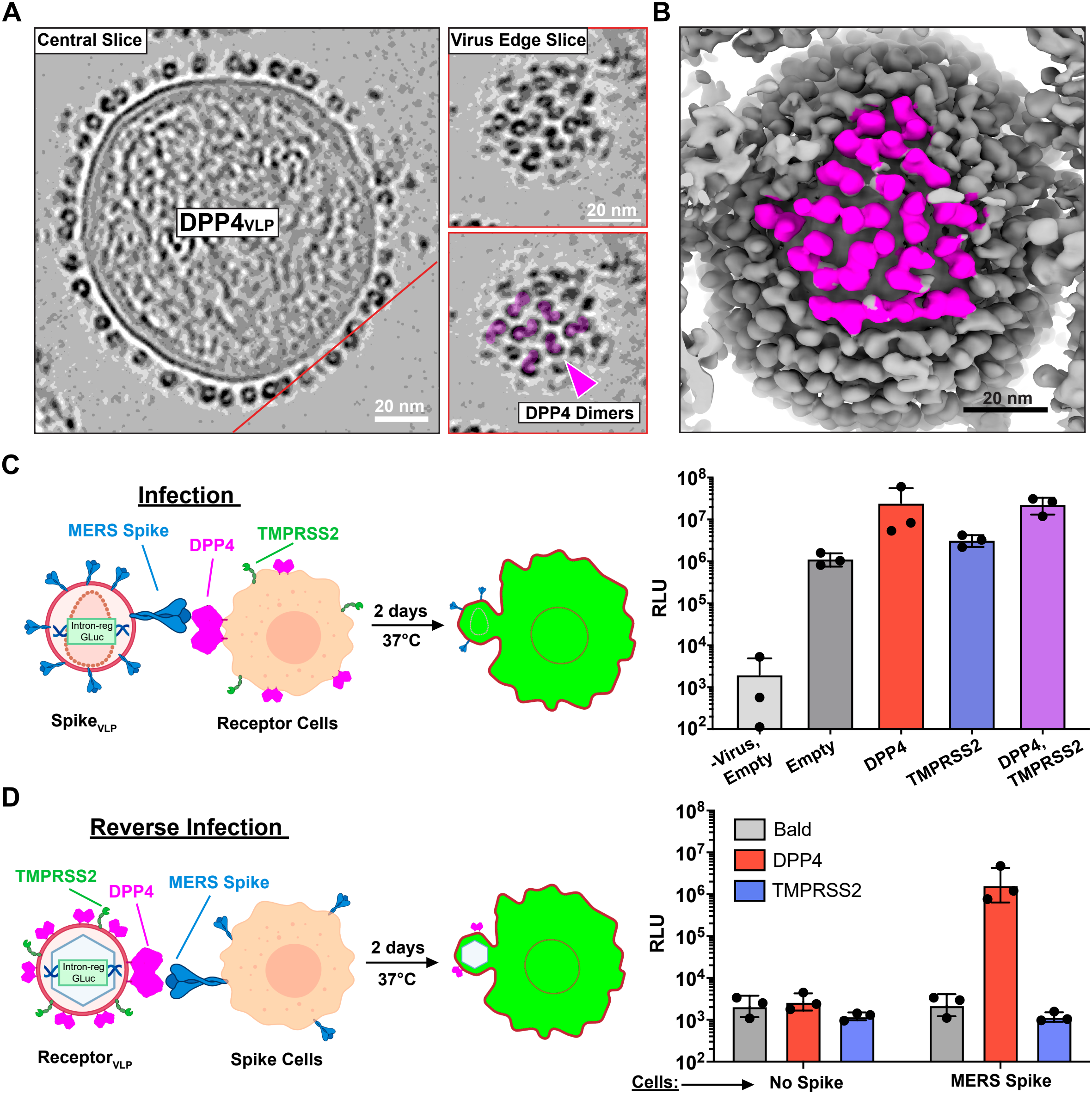
Generation of DPP4_VLPs_ to study MERS-CoV Spike-DPP4 interactions in membranes. (A) MLV virions decorated with DPP4 (DPP4_VLPs_) were plunge-frozen and analyzed by cryoET. A central slice of a virion is shown, along with a slice along the virion surface. DPP4 receptors are highlighted in magenta and indicated by the arrow. Scale bar: 20 nm. (B) Surface rendering of the DPP4_VLP_ in (A). Selected DPP4 dimers are colored magenta. Scale bar: 20 nm. (C) HIV-1 virions decorated with MERS-CoV Spikes carrying an intron-regulated Gaussia luciferase reporter gene were used to infect HEK293T/17 cells expressing DPP4 and/or TMPRSS2. Two days post-infection, supernatants were assessed for Gaussia luciferase activity. Results shown are the mean of three technical replicates from three independent experiments. (D) MLV virions decorated with DPP4 or TMPRSS2 (DPP4_VLPs_) carrying an intron-regulated Gaussia luciferase reporter were used to infect HEK293T/17 cells expressing MERS-CoV Spike. Two days post-infection, supernatants were read for Gaussia luciferase activity. Results shown are the mean of three technical replicates from three independent experiments.

### MERS-CoV Spikes transition into prehairpin intermediates

To test how DPP4 would trigger MERS-CoV Spike activation, we incubated Spike_VLPs_ and DPP4_VLPs_ together at 4 °C, then transitioned to 37 °C or kept the sample at 4 °C before plunge freezing and cryoET analysis. Spikes incubated at 37 °C transitioned into ∼20 nm long rod-like structures which bridged the Spike– and DPP4-decorated VLP membranes (Figure 2A). We also found DPP4_VLPs_ coated with shed S1 subunits, indicating that S1/S2 subunits dissociate after Spike activation (Figure 2B). Although we observed activated prehairpin intermediates, we did not observe hemifusion events, which are facilitated by S2’ cleavage.^22,25^ Additionally, not all of the prefusion Spike-DPP4 complexes were activated into prehairpin intermediates after incubation at 37 °C (Figure 2A). We then quantified the number of intact prefusion Spike-DPP4 complexes per membrane-membrane interface with or without temperature activation (Figure 2C, left). While temperature activation significantly reduced the number of prefusion Spike-DPP4 complexes (Figure 2C, left; p<0.0001), many remained intact. We compared these results with our previous dataset of SARS-CoV-2 Spike_VLP_s and ACE2_VLPs_ prepared with an identical protocol (Figure 2C, right).^20^ We found that few prefusion SARS-CoV-2 Spike-ACE2 complexes remained after temperature activation, despite having more initial prefusion Spike-ACE2 complexes per interface after incubation at 4 °C (Figure 2C, right; p<0.0001). These results suggest that temperature activation of MERS-CoV Spike-DPP4 complexes may be less efficient compared to activation of SARS-CoV-2 Spike-ACE2 complexes, which may reflect the less efficient furin cleavage site at the S1/S2 subunit boundary.^46^

**Figure 2:**
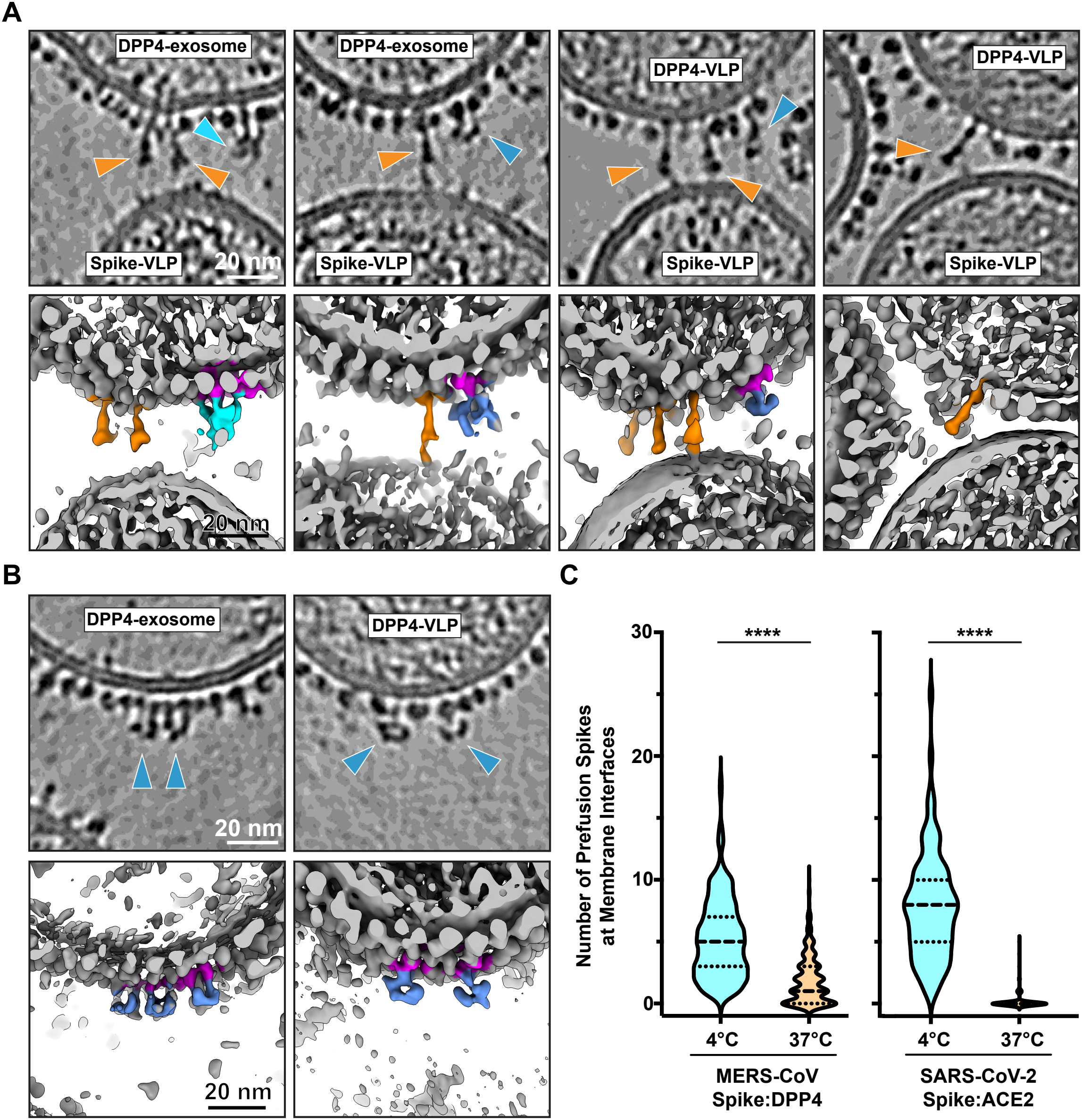
MERS-CoV Spikes transition into prehairpin intermediates. (A) MERS-CoV Spike_VLPs_ were incubated with DPP4_VLPs_ for 30 min at 37 °C before plunge freezing and cryoET analysis. Tomographic slices (top panels) and surface renderings (bottom panels) are shown. Arrows and coloring indicate prehairpin intermediate Spikes (orange), prefusion Spike (cyan), shed S1 subunits (blue), and bound DPP4 (magenta). (B) Examples of shed S1 subunits remaining on DPP4 dimers. Scale bar: 20 nm. (C) MERS-CoV prefusion Spikes are incompletely temperature activated into prehairpin intermediates. Activation of MERS-CoV Spikes (left) and SARS-CoV-2 Spikes (right) at 4 °C and 37 °C in the presence of DPP4_VLPs,_ or ACE2_VLPs,_ respectively. SARS-CoV-2 data was analyzed from a previous dataset prepared with the same protocol.^20^ Activation was assessed by manually counting the number of prefusion Spike-receptor complexes at each membrane interface. MERS-CoV Spike:DPP4 4 °C (n = 217 interfaces, median = 5), MERS-CoV Spike:DPP4 37 °C (n = 389 interfaces, median = 1), SARS-CoV-2 Spike:ACE2 4 °C (n = 94 interfaces, median = 8), SARS-CoV-2 Spike:ACE2 37 °C (n = 139 interfaces, median = 0). The number of prefusion Spike-receptor complexes per interface at 4 °C and 37 °C were compared using Mann-Whitney U tests (****, p<0.0001).

### DPP4 cross-links MERS-CoV Spikes in membranes

To test if DPP4 dimers could cross-link Spikes in membranes, we incubated DPP4_VLPs_ and Spike_VLPs_ together at 4 °C before plunge freezing and cryoET analysis. Tomographic slices and isosurface views showed Spike clusters at membrane interfaces with apparent Spike cross-linking by DPP4 dimers (Figure 3A). Subtomogram averaging of these Spike-DPP4 complexes (Figure 3B-C, Figure S2, S3, 11.4 Å resolution, C3 symmetry; 14.7 Å resolution, C1 symmetry) showed that each RBD of the Spike was occupied by one DPP4 dimer (Figure 3B-C).^20^ We did not observe DPP4 dimers binding to 2-RBDs on the same Spike. This binding mode would leave the other DPP4 protomer free for binding and cross-linking other neighboring Spikes.

**Figure 3.**
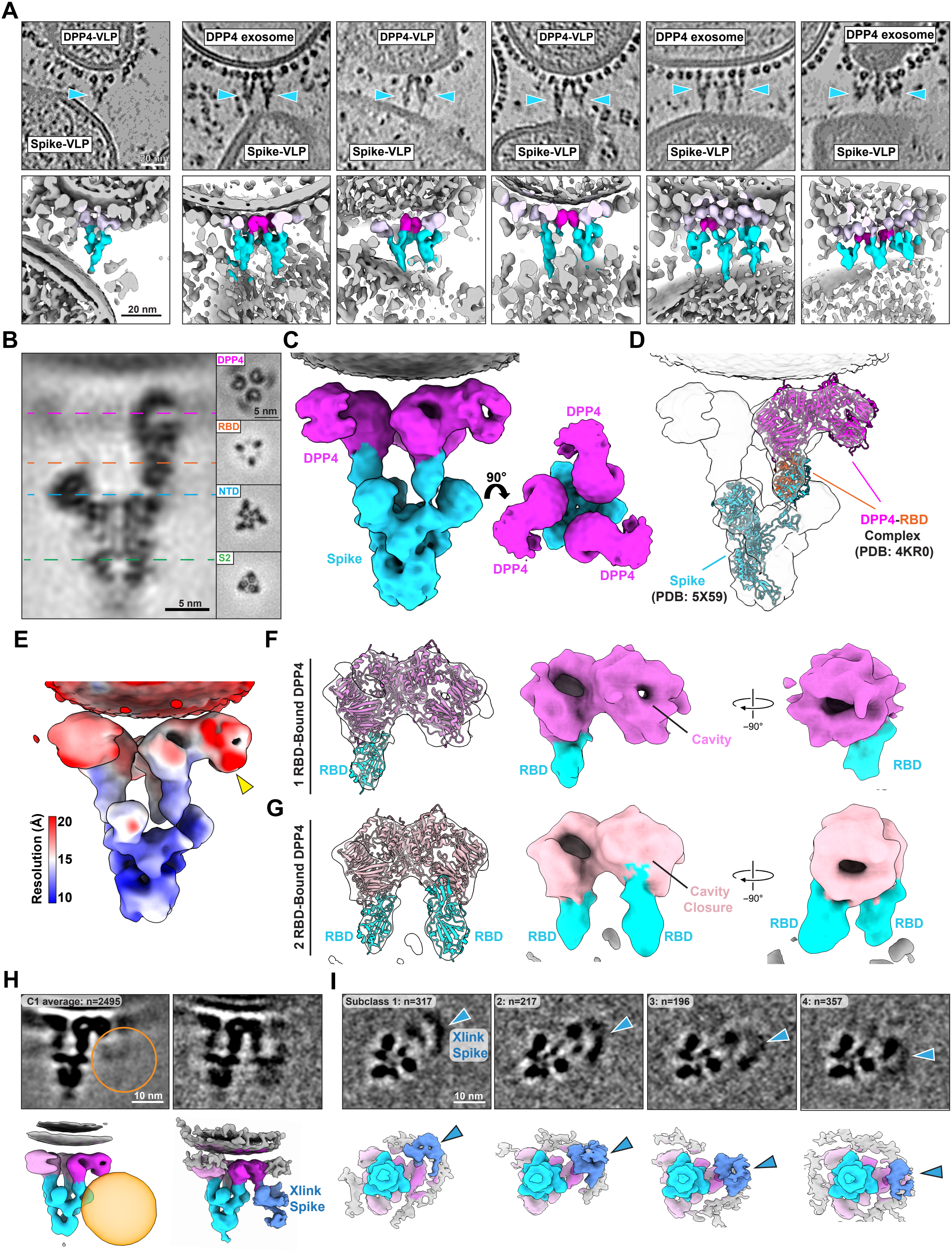
Subtomogram averaging of MERS-CoV Spike-DPP4 complexes reveals Spike cross-linking by DPP4. (A) MERS-CoV Spike_VLPs_ were incubated with DPP4_VLPs_ for 60 min at 4 °C before plunge freezing and cryoET analysis. Tomographic slices (top panels) and surface rendering (bottom panels) are shown. Arrows and coloring indicate prefusion Spike (cyan), bound DPP4 dimers (light pink), and DPP4 dimers cross-linking Spikes (magenta). Scale bar: 20 nm. (B) Subtomogram averaging was performed on Spike-DPP4 complexes with C3 symmetry. A slice through the center of the volume is shown. Panels to the right are slices along the length of the structure. Scale bar: 5 nm. (C) Isosurface rendering of (B). Cyan: Spike, magenta: DPP4. (D) The structure of MERS-CoV Spike in the 3 RBD-up open conformation (PDB:5X59) and the structure of DPP4 bound with soluble MERS-CoV RBD (PDB:4KR0) were independently rigidly fitted into the cryoET density.^12,41^ (E) Local resolution analysis was performed on the C1 average Spike-DPP4 complex. The unbound DPP4 monomer with relatively low local resolution is indicated. (F,G) RBD-bound DPP4 dimers were extracted from the C1-average Spike-DPP4 complex positions and refined independently. Classification separated the particles into 1 RBD-bound (F) and 2 RBD-bound (G) DPP4 dimers. The more prominent DPP4 cavity on the asymmetric 1 RBD-bound DPP4 structure is indicated. (H) WMD PCA classification was performed on the C1 average Spike-DPP4 complex structure solved with PEET. The left panels show the average structure and the PCA-mask (orange), the right panels show a representative subclass. Top panels: 2D slices, bottom panels: corresponding isosurfaces. Scale bar: 10 nm. (I) Bottom views of representative subclasses from (H), showing different positions of cross-linked Spike density (dark blue). The number of particles in each subclass is indicated. Scale bar: 10 nm.

We next rigid fit atomic models of the MERS-CoV Spike ectodomain (PDB:5X59, 3-RBD open conformation) and a DPP4-RBD complex (PDB:4KR0) independently into the cryoET density map (Figure 3D).^12,41^ While these models agreed with the cryoET density map when fit independently, superimposing the RBDs led to a disagreement of the DPP4 model with the density map (Figure S4A-B). The RBD positions of the two independently rigid fit structures showed disagreement, with a ∼11 Å mass center shift of the RBDs (Figure S4C). We then compared the mass center distances between the three RBDs for the rigid fit Spike ectodomain structure and three models of the rigid fit DPP4-RBD complex (Figure S4D). The RBD distances between the rigid fit DPP4-RBD models were approximately 15 Å shorter than the RBD distances of the Spike soluble ectodomain (Figure S4D). This suggested that the MERS-CoV Spike:DPP4 complex adopted a less open conformation of the RBDs than predicted by a previous structure of the ectodomain in the 3 RBD-up conformation.^12^

We additionally solved the C1 average Spike-DPP4 complex to examine heterogeneity and DPP4 cross-linking of Spikes. Local resolution analysis of the C1 average structure showed lower resolution in the unbound DPP4 monomers (Figure 3E). DPP4 dimers connected to Spikes were then extracted and refined independently (Figure S2E). After refinement and classification on the weak RBD density corresponding to the cross-linked Spikes, we obtained the structure of 1 RBD-bound and 2 RBD-bound DPP4 dimers at 14 Å and 15 Å, respectively (Figure 3F,G, Figure S3). While the 2 RBD-bound DPP4 dimer appeared approximately C2 symmetric, the 1 RBD-bound DPP4 showed strong asymmetry and contained a more prominent cavity near the DPP4 catalytic pocket (Figure 3F,G).

To further examine DPP4 cross-linking of Spike, we independently solved a C1 average structure in PEET to perform wedge-masked difference principal components analysis (WMD PCA) (Figure S2A, S3A). The C1 average structure showed weak density corresponding to cross-linked Spikes (Figure 3H). Subclasses from focused classification on this region showed adjacent cross-linked Spikes at different positions relative to the averaged Spike (Figure 3I, bottom views). Upon examination of these different subclasses via volume morphing, we found that these different positions of cross-linked Spikes may be facilitated by flexibility in the DPP4 dimerization interface, as well as flexibility in the RBD (Video S1).

### Mutations in DPP4 that disrupt dimerization affect MERS-CoV Spike-mediated virus entry kinetics

To test whether DPP4 dimerization functionally impacts MERS-CoV Spike fusion, we introduced mutations into the DPP4 transmembrane (TM) domain and ectodomain previously shown to disrupt DPP4 dimerization in membranes (Figure 4A).^39,47^ Two DPP4 mutant constructs were generated: one with the first 50 N-terminal amino acids of DPP4 swapped with the first 50 amino acids of sucrase isomaltase (SI) and an F713A mutation in the ectodomain (DPP4 SI-F713A), and one with the two point mutations A14P (in the TM domain) and F713A (DPP4(A14P, F713A); Figure 4A). Plasmids expressing these DPP4 mutants were transfected into HEK293T/17 cells and cell lysates were assessed for DPP4 dimerization by Blue Native PAGE and reducing/non-reducing SDS-PAGE by Western blot (Figure 4B-C). Blue Native PAGE confirmed partial disruption of dimerization for both DPP4 SI-F713A and DPP4(A14P, F713A) constructs (Figure 4B). DPP4 SI-F713A showed one clear band for monomeric and dimeric forms, while DPP4(A14P, F713A) showed two bands for both monomeric and dimeric forms (Figure 4B). Reducing/non-reducing SDS-PAGE with the same cell lysates also confirmed disruption of dimerization, with both mutant constructs appearing completely monomeric in non-reducing conditions (Figure 4C).

**Figure 4.**
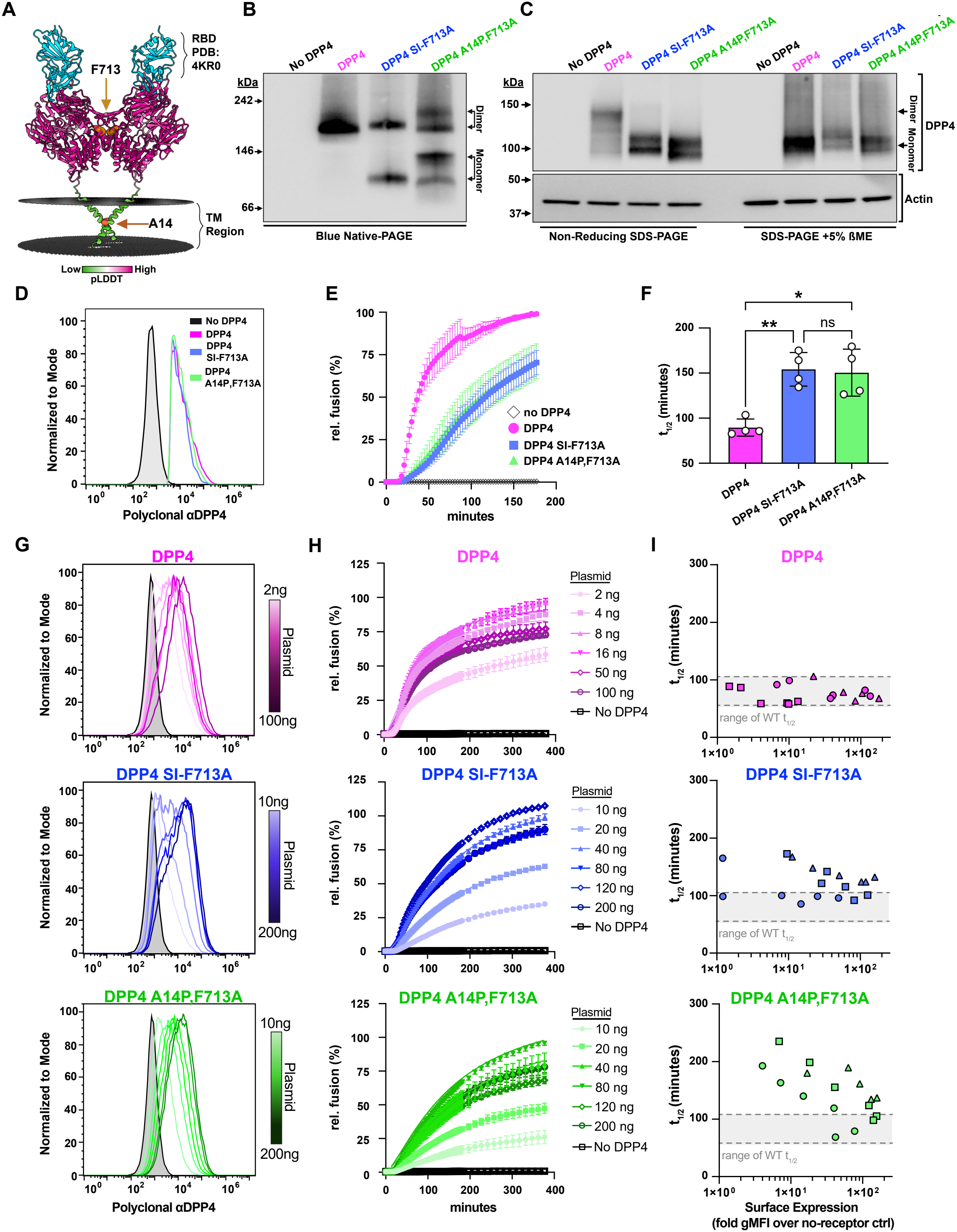
Mutations in DPP4 that disrupt dimerization affect MERS-CoV Spike-mediated virus entry kinetics. (A) The full-length DPP4 structure was predicted by AlphaFold 3 for visualization.^60^ The model is colored by the predicted Local Distance Difference Test (pLDDT, green to pink). The TM region was approximated by the PPM 3.0 server and two mutations previously shown to disrupt dimerization are highlighted in orange.^39,47,70^ The MERS RBD region (cyan) was placed by superimposing PDB:4KR0 onto the predicted structure.^41^ (B-C) SDS-PAGE and Western blot analysis of DPP4 dimerization in cells. Plasmids encoding DPP4 with or without indicated mutations were transfected into HEK293T/17 cells. Cell lysates were analyzed by Blue-Native PAGE (B) or non-reducing/reducing SDS-PAGE (C). Results are representative of two biological replicates. (D-F) HEK293T/17 cells were transfected with plasmids encoding DPP4, DPP4 SI-F713A, DPP4(A14P, F713A) or empty vector, along with eGFP, PH-LgBiT, and TMPRSS2. (D) Cells were analyzed for cell surface expression using anti-human DPP4 APC antibody. One representative experiment is shown from 4 biological replicates. (E) The same cells in (D) were used in a split-nanoluciferase virus-cell entry kinetics assay using MERS-CoV Spike-decorated HIV pseudovirus labeled with CypA-HiBiT. Shown is the mean of 4 biological replicates that were performed in technical triplicates. Error bars represent the standard deviation from the mean. (F) t_1/2_ values for virus entry kinetics were calculated from the 4 biological replicates and compared using a repeated measure one-way ANOVA with Geisser-Greenhouse correction followed by Tukey’s multiple comparisons test (*p < 0.05, **p < 0.01, ns = non-significant). Shown are mean ± SD. (G-I) HEK293T/17 cells were transfected as in (D-F) but with varying amounts of indicated DPP4 plasmids. (G) Cell surfaces were stained using a polyclonal goat anti-DPP4 antibody, followed by an anti-goat AF647-conjugated antibody. Results are representative of two biological replicates. (H) The same cells shown in (G) were used for a virus-cell entry kinetics assay. One representative experiment is shown from two biological replicates and error bars represent the standard deviation from triplicate wells (technical replicates). (I) The scatter plots show cell surface expression of DPP4 (fold gMFI over non-receptor control cells) compared to the t_1/2_ values for indicated mutants. Data from independent experiments (circles, triangles, squares) are shown for WT and mutants. Dashed lines and grey background indicate the t_1/2_ range of DPP4 WT.

We compared DPP4 with the two mutants DPP4 SI-F713A and DPP4(A14P, F713A) for virus-cell entry kinetics and cell surface expression by flow cytometry in parallel. Different amounts of DPP4 (4 ng), DPP4 SI-F713A (40 ng) and DPP4(A14P, F713A) (40 ng) plasmids were transfected into HEK293T/17 cells to obtain comparable levels of cell surface expression (Figure 4D). Mutations in DPP4 led to a 61-65 min delay of virus-fusion kinetics (Figure 4E,F) when comparing the mean t_1/2_ with the fusion kinetics of WT DPP4 expressing cells. In addition to the polyclonal anti-DPP4 antibody, DPP4 staining with a MERS RBD-Fc construct confirmed similar or higher cell-surface levels of DPP4 SI-F713A and DPP4 binding (Figure S5A). Parallel virus-cell entry kinetics in these experiments showed an approximately 53 min difference between the mean t_1/2_ of WT and SI-F713A (Figure S5B,C).

Next, we analyzed the effects of the mutations that compromise DPP4 dimerization on fusion kinetics over different levels of cell-surface expression by titrating the amounts of plasmid (Figure 4G-I). We measured cell surface expression using a polyclonal anti-DPP4 antibody in parallel with the virus-cell fusion kinetics (Figure 4G, Figure S6A-B). While DPP4 retained similar fusion kinetics across a range of cell surface expression, the dimerization mutants showed slower fusion kinetics than WT DPP4 at lower levels of cell surface expression (Figure 4H,I). Altogether, our data show DPP4 dimers cross-link MERS-CoV Spikes in membranes, and mutations that disrupt dimerization of DPP4 reduce the rate of virus-cell fusion.

## Discussion

Cross-linking SARS-CoV-2 Spike by ACE2 receptor dimers been observed and implied for MERS-CoV Spike bound to DPP4 receptor dimers,^20,48^ yet the functional importance of receptor dimerization for virus entry has remained unknown. In this study, we presented MERS-CoV Spike and DPP4 receptor in membranes on virus-like particles to study their interaction and used fusion kinetics to elucidate the influence of DPP4 dimerization on virus entry. Upon binding of DPP4, MERS-CoV Spike transitioned into prehairpin intermediates, indicating that DPP4 on VLPs is sufficient to trigger conformational changes and refolding of MERS-CoV Spike. Subtomogram averaging revealed cross-linking of DPP4 between the RBDs of MERS-CoV Spike protomers from two neighboring trimers. This inter-Spike cross-linking by WT DPP4 accelerated fusion kinetics of MERS-CoV VLPs compared to DPP4 mutants. Together, these observations suggest that cross-linking by dimeric receptors locally concentrates viral Spike proteins at membrane interfaces, a step that may accelerate virus fusion.

Receptor-mediated Spike clustering is not unique to MERS-CoV Spike. SARS-CoV-2 Spike trimers became cross-linked with ACE2 dimers at membrane interfaces prior to refolding.^20^ Soluble MERS-CoV Spike bound only one of the DPP4 protomers leaving the remaining protomer free to potentially cross-link neighboring Spike proteins.^48^ Additionally, receptor dimerization is prevalent in alphacoronaviruses where dimeric APN has been observed to cross-link two neighboring Spike trimers of HCoV-229E.^49^ The betacoronaviruses Mouse hepatitis coronavirus (MHV) and porcine hemagglutinating encephalomyelitis virus (PHEV) similarly bind to the dimeric receptors CEACAM1a and dipeptidase 1 (DPEP1), respectively.^50–52^ In contrast, the heart-nosed bat coronavirus KY43 interacts at the dimerization epitope of its receptor CEACAM6,^53^ which may prevent receptor dimerization and efficient local clustering of Spike. The use of the cross-linking compatible dimeric receptors may indicate a shared feature of how some coronaviruses initiate entry through increasing Spike proteins at membrane interfaces rather than through lateral diffusion. Even though the exact number of Spike proteins required for fusion remains unknown, it was previously shown that multiple postfusion structures of SARS-CoV-2 Spike accumulated at fusion pores.^22^

In summary, coronavirus Spike cross-linking by distinct dimeric host receptors highlights a shared mechanism of virus entry. The current study provides a structural and functional basis for this mechanism by showing that these receptors can cross-link Spikes in membranes, and that cross-linking facilitates viral entry. Receptor-mediated cross-linking of Spike proteins may offer additional insights into inhibitor and antibody design strategies.

## Resource availability

### Lead Contact

Requests for further information and resources should be directed to and will be fulfilled by the lead contacts, Michael W. Grunst and Walther Mothes.

## Material Availability

All reagents generated in this study will be made available by the lead contact with a completed Material Transfer Agreement.

## Data and Code availability

The cryoEM structures have been deposited to the Electron Microscopy Data Bank (EMDB). CryoET structural density maps for 1-MERS-RBD bound to DPP4, 2-MERS-RBD bound to DPP4, MERS-CoV Spike-DPP4 complex (C1, PEET), MERS-CoV Spike-DPP4 complex (C1, RELION) and MERS-CoV Spike-DPP4 complex (C3, RELION) have been deposited under accession codes EMD-90247, EMD-90248, EMD-90243, EMD-90220, EMD-90219, respectively. This paper does not report original code. Any additional information required to analyze the data reported in this paper is available from the lead contact upon request.

## Acknowledgements

We thank Shenping Wu and Jianfeng Lin for cryoEM support. CryoEM data were collected at the Yale CryoEM Resource. The Yale CryoEM Resource is funded in part by the National Institutes of Health (NIH; grant S10OD023603). This work was supported by the NIH/NIAID grants R01 AI163395 to W.M. and NIH F31 AI176650 to M.W.G; A.S. and M.W.G. were recipients of the Gruber Science Fellowship. M.W.G was additionally supported by the NIH T32 AI055403.

## Author contributions

M.W.G., P.D.U, W.L., and W.M. conceived experiments. M.W.G. prepared cryoET samples and performed subtomogram averaging. M.W.G and W.L. collected cryoET data. M.W.G. analyzed cryoET data. M.W.G. and A.S. performed molecular cloning, fusion assays and Western blots and analyzed the in vitro data. M.M.A. and C.B.W. prepared MERS-RBD-Fc. D.M provided resources. M.W.G. and A.S. wrote the original manuscript draft. M.W.G. and A.S. designed and prepared figures. W.L., P.D.U. and W.M. supervised the work. P.D.U., M.W.G. and W.M. secured funding. All authors reviewed and edited the manuscript.

## Methods

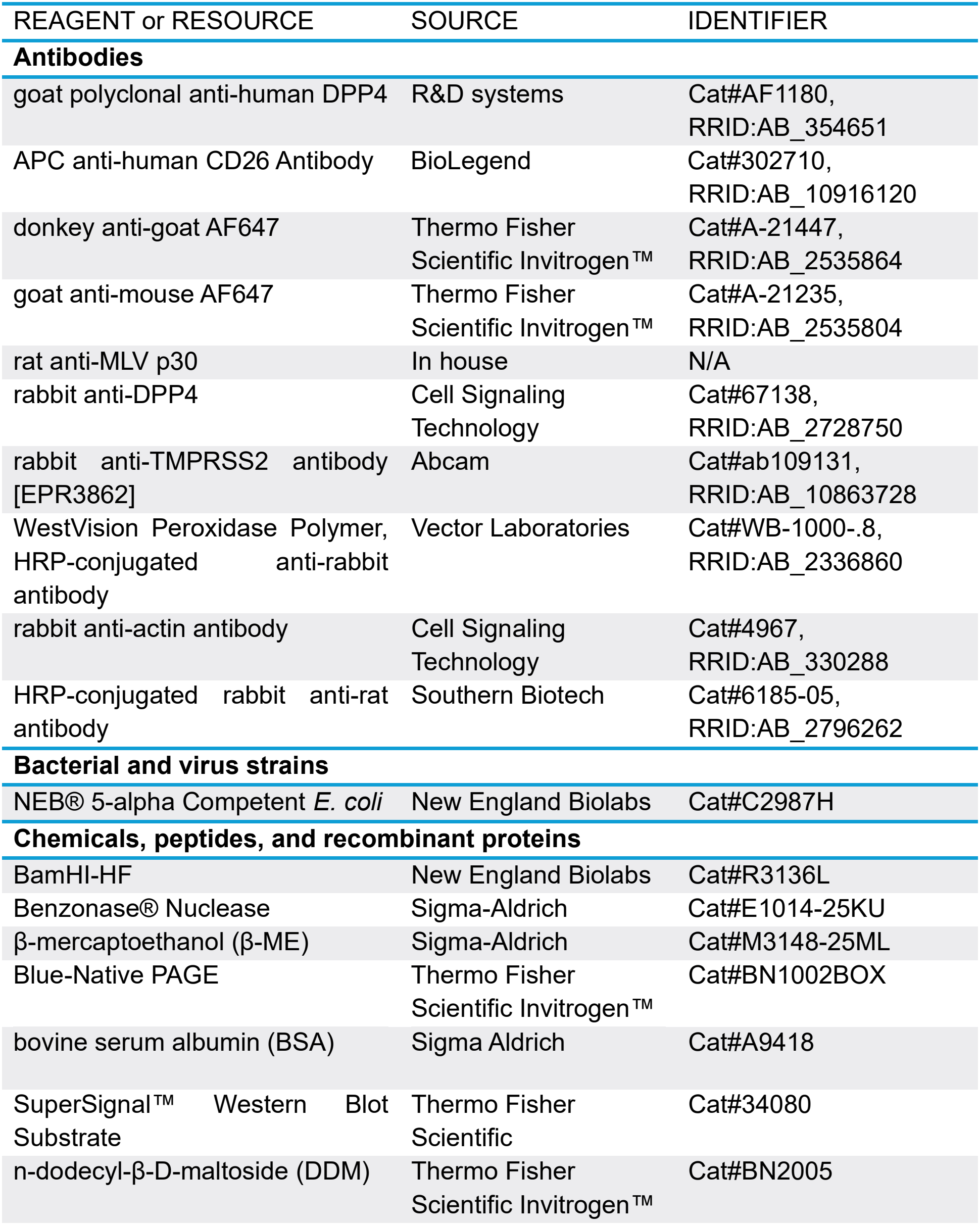
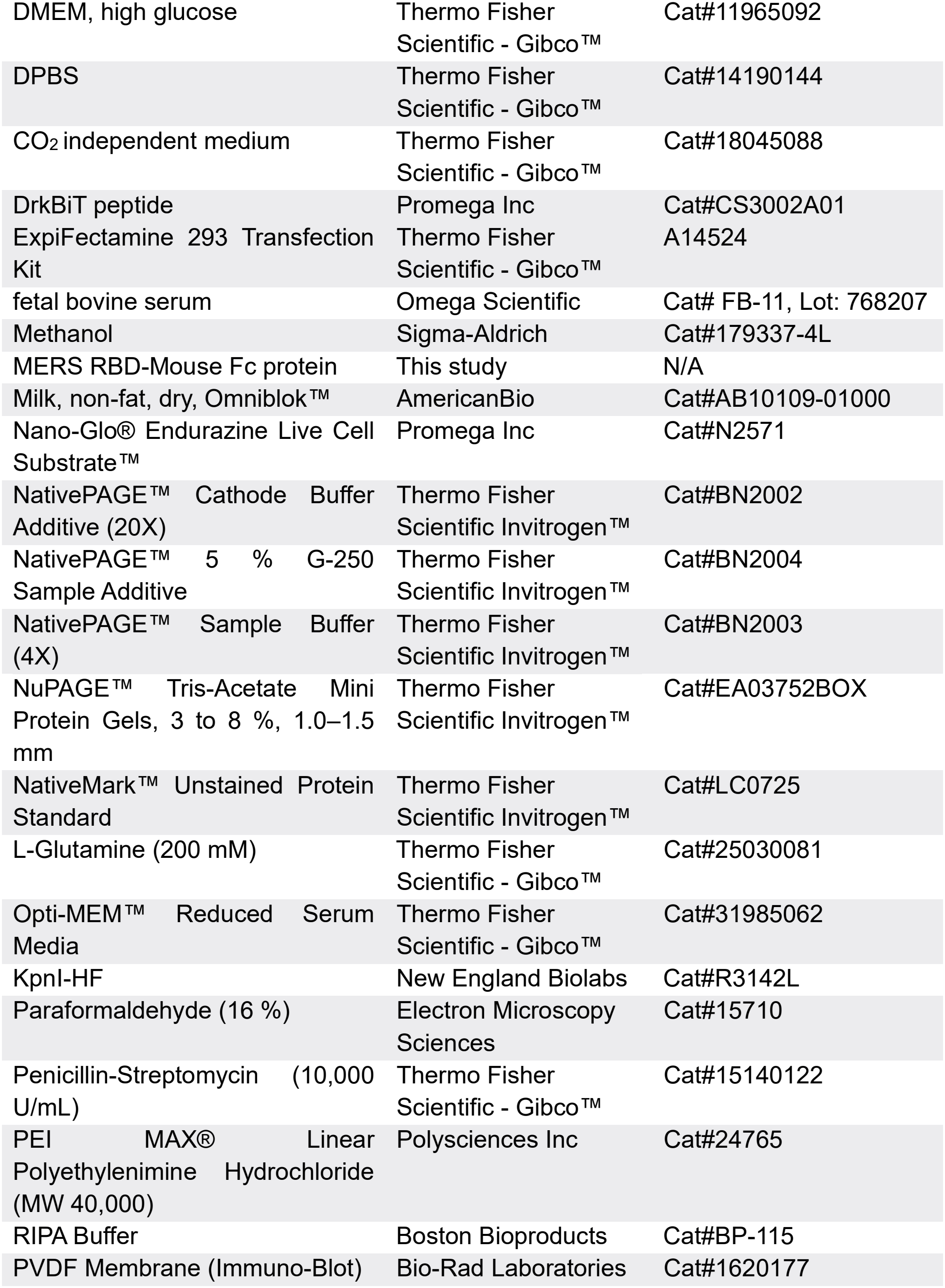
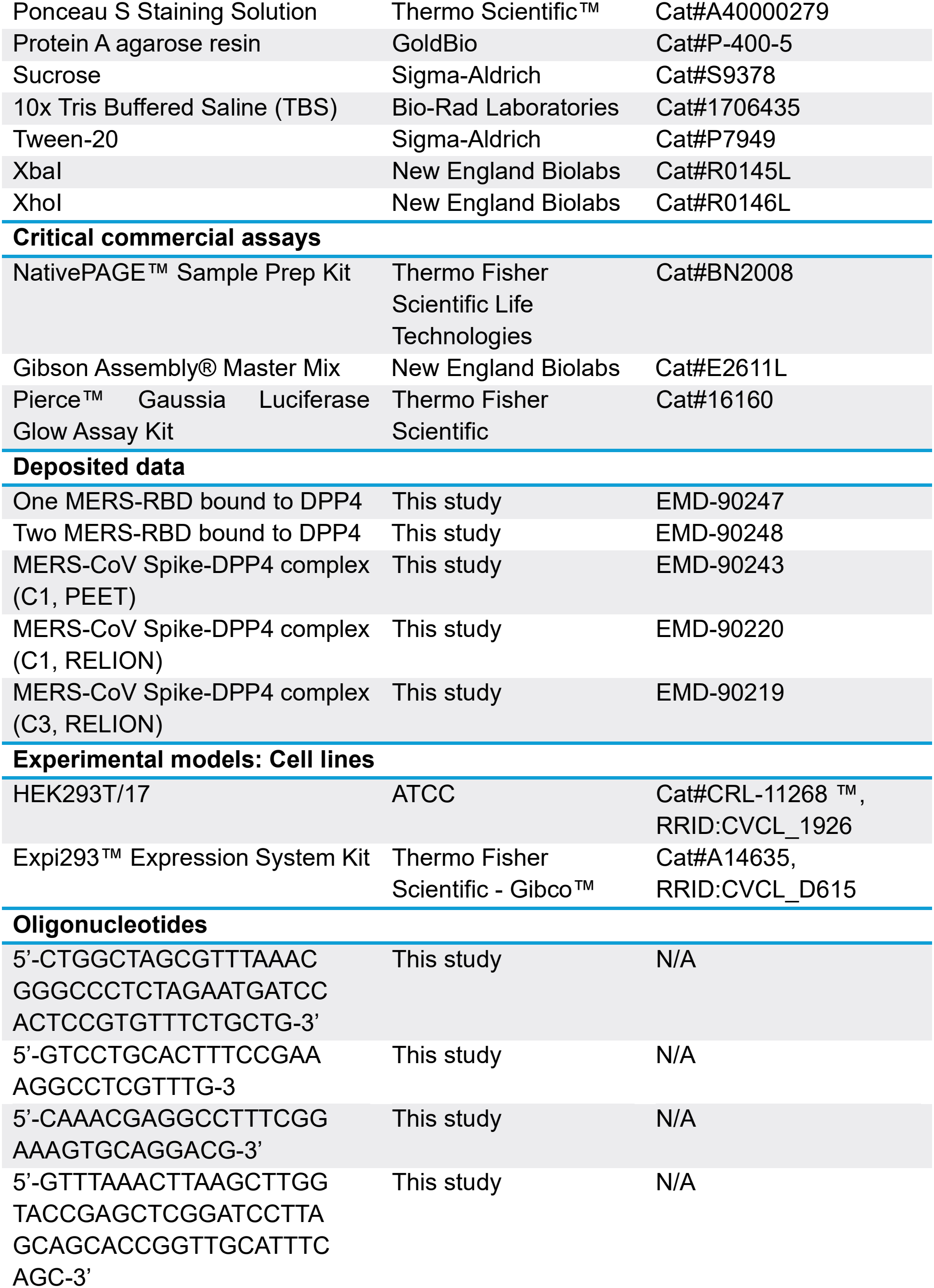
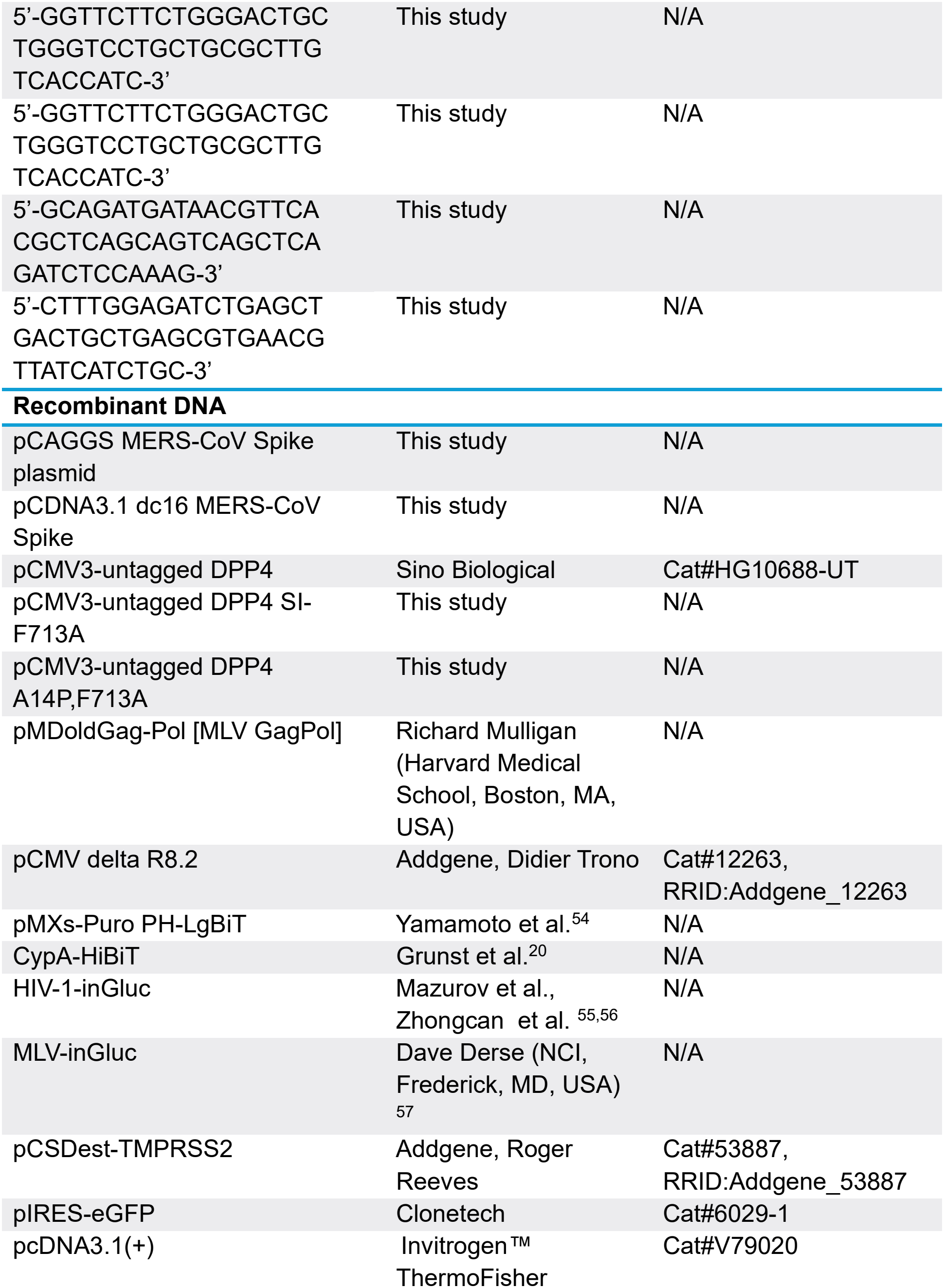
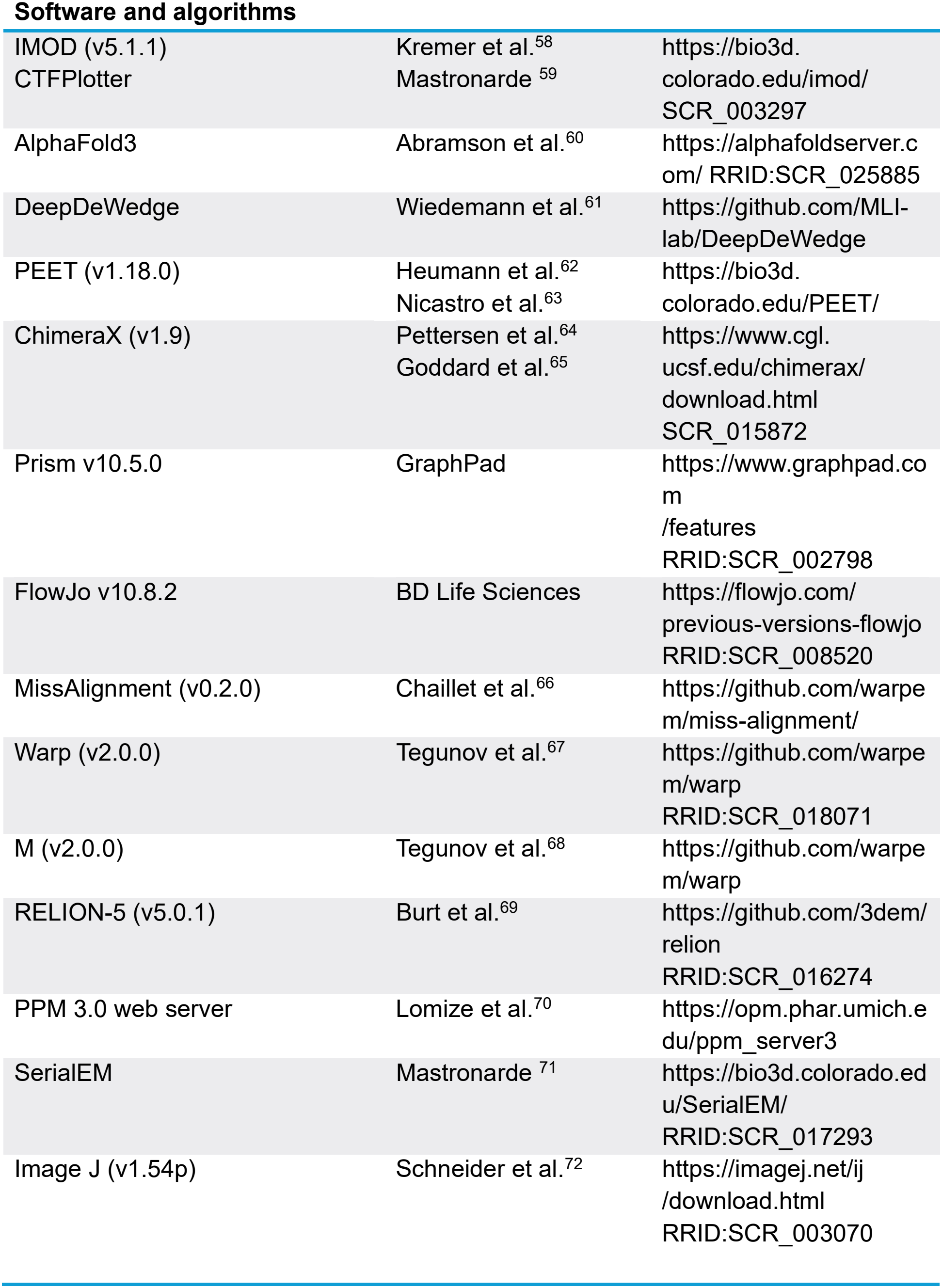
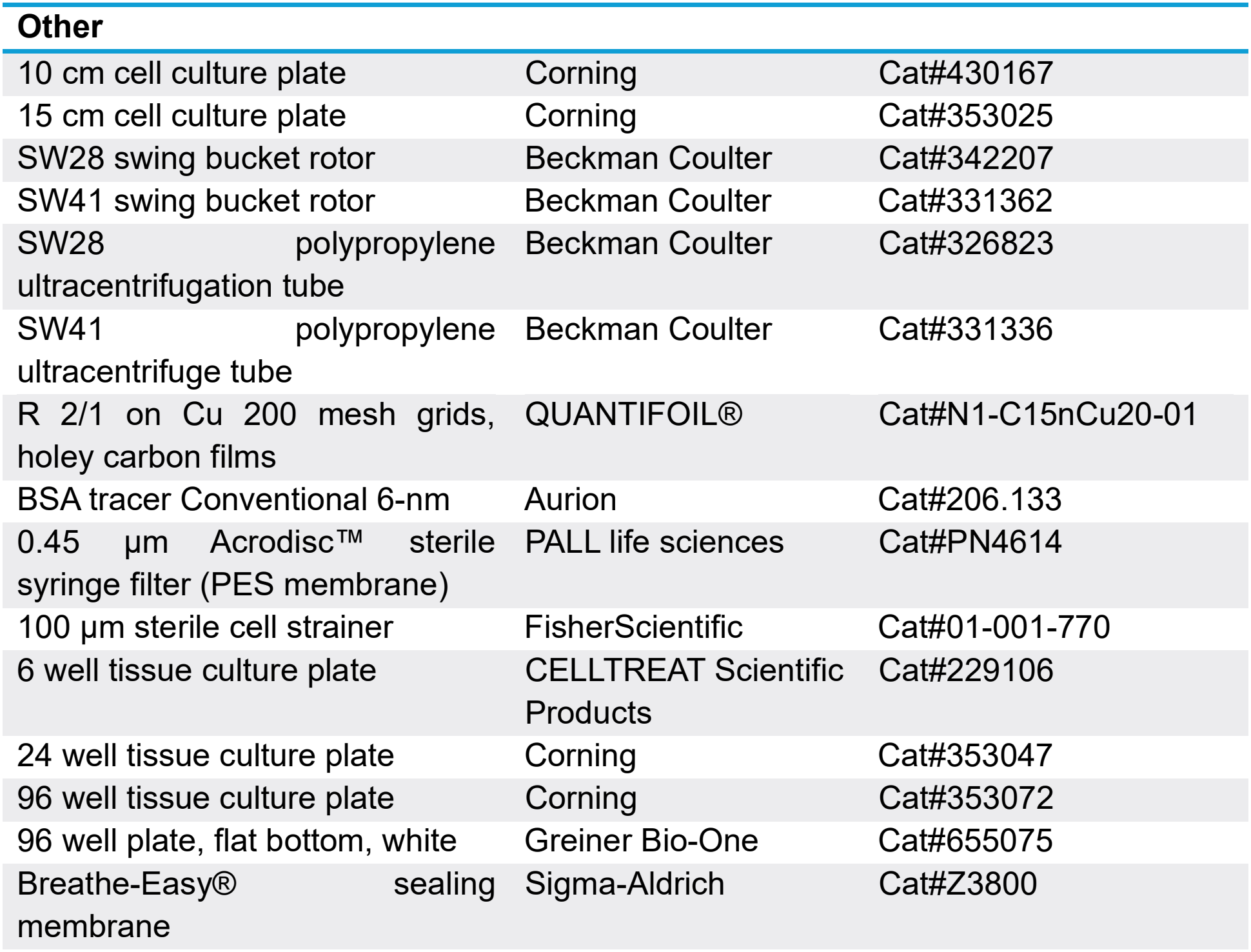
Key resource table.

### Plasmids

MERS-CoV Spike-expressing plasmid was a gift from Dr. Craig Wilen and used to generate dc16 MERS-CoV Spike used in this study. PCR mutagenesis was performed to truncate the C-terminal 16 amino acids and introduce the Q1020R variant into the MERS-CoV Spike sequence before cloning via 3-part Gibson Assembly into pcDNA3.1 vector digested with XhoI and BamHI using the primers (5’-GCTGGCTAGCGTTTAAACGGGCCCTCTAGAATGATCCACTCCGTGTTTCTGCTG-3’, 5’-CGTCCTGCACTTTCCGAAAGGCCTCGTTTG-3’,5’-CAAACGAGGCCTTTCGGAAAGTGCAGGACG-3’, 5’– GTTTAAACTTAAGCTTGGTACCGAGCTCGGATCCTTAGCAGCACCGGTTGCATTTCAGC-3’). The C-terminal 16 amino acids were excluded to increase cell surface expression and packaging onto lentiviral virus-like particles. The resulting MERS-CoV Spike amino acid sequence is identical to the Jordan/2015 Clade B isolate (Genbank accession number: KU233364.1; less the 16 C-terminal amino acid deletion). The DPP4 expression plasmid was obtained from Sino Biological (#HG10688-UT). The DPP4 SI-F713A construct was generated by swapping the N-terminal 50 amino acids of DPP4 with the 50 N-terminal amino acids of Sucrase Isomaltase (Genbank accession number: BC132860.1) and introducing the F713A mutation. This gene fragment was synthesized by Twist Bioscience and cloned into pCMV-3 vector (digested with KpnI and XbaI) via Gibson assembly. The A14P,F713A double mutant was generated by PCR mutagenesis and 2-part Gibson assembly of the pCMV-3 DPP4 plasmid using the primers (5’– GGTTCTTCTGGGACTGCTGGGTCCTGCTGCGCTTGTCACCATC-3’, 5’– GATGGTGACAAGCGCAGCAGGACCCAGCAGTCCCAGAAGAACC-3’, 5’– GCAGATGATAACGTTCACGCTCAGCAGTCAGCTCAGATCTCCAAAG-3’, 5’-CTTTGGAGATCTGAGCTGACTGCTGAGCGTGAACGTTATCATCTGC-3’).

The MLV Gag Pol plasmid (pMDoldGag-Pol) was a gift from Richard Mulligan (Harvard Medical School, Boston, MA, USA). The HIV Gag Pol pCMV delta R8.2 construct (expressing HIV-1 Gag/Pol, Tat, and Rev) was gifted from Didier Trono (Addgene plasmid #12263). For virus-cell fusion assays, the PH-LgBiT plasmid (LgBiT-tagged to pleckstrin homology domain of human phospholipase Cδ at the N terminus) was gifted from Zene Matsuda,^54^ and construction of the CypA-HiBiT plasmid was described previously.^20^ The plasmid encoding an intron-regulated HIV-based Gaussia luciferase reporter (HIV-1-inGluc) was described previously,^55,56^ and the plasmid encoding the intron-regulated MLV-based Gaussia luciferase reporter (MLV-inGluc) was a gift from Dave Derse (NCI, Frederick, MD, USA).^57^ The TMPRSS2 plasmid was a gift from Roger Reeves (Addgene #53887). The pIRES-eGFP plasmid was obtained from Clonetech (#6029-1).

### CryoET Sample Preparation and Acquisition

The HEK293T/17 cells used to generate VLPs were cultured in DMEM containing 10 % fetal bovine serum, 100 U/ml penicillin, 100 µg/ml streptomycin, and 2 mM L-Glutamine (DMEM complete medium). DPP4_VLPs_ were generated by transfecting 15 µg of MLV Gag Pol plasmid and 15 µg of DPP4 plasmid into a 15 cm dish of HEK293T/17 cells using PEI transfection (9 dishes, 20 ml DMEM complete medium each). MERS-CoV Spike_VLPs_ were generated by transfecting 15 µg of HIV Gag Pol pCMV R8.2 plasmid and 15 µg of MERS-CoV Spike dc16 plasmid into a 15 cm dish of HEK293T/17 cells using PEI transfection (9 dishes, 20 ml DMEM complete medium each). Two days post-transfection, viral supernatants were cleared by centrifugation (10 min, 600 × *g*) and subsequently pelleted with ultracentrifugation using a Beckman SW28 rotor (2 h, 25,000 rpm, 4 °C). The viral pellets were resuspended in 50-70μl of D-PBS (∼2,500-3,500X concentration) and mixed at a 2:1 Spike_VLP_:DPP4_VLP_ volume ratio based on visual assessment of turbidity. Mixed VLPs were split into two tubes and kept on ice for 30 min. One tube was transitioned to 37 °C for 30 min before returning to ice. Samples were added to glow-discharged (25 mA for 35 sec, Bal-tec^TM^) holey copper mesh grids (QUANTIFOIL R 2/1, 200 mesh) which had been pre-blotted with fiducial gold, manually front blotted, and vitrified in liquid ethane using a home-made gravity plunger.

CryoET data were acquired on a 300 kV Titan Krios^TM^ electron microscope with a post-column Gatan energy filter and a Gatan K3 direct electron detector in counting mode using SerialEM software.^71^ Tomographic tilt series were collected using a single-axis dose-symmetric scheme from –60°-60° with a 3° step size. The pixel size was 1.346 Å with a nominal magnification of 64,000X. Raw images were collected in dose-fractionation mode with a cumulative dose of 123 e^−^ per Å^2^. Data were acquired with a target defocus of –3 to –4 µm using a 70 µm objective aperture and the energy filter at zero-loss imaging mode with a 20 eV slit. Altogether, 78 tomograms were collected with VLPs incubated at 4 °C, and 64 tomograms were collected with VLPs incubated at 37 °C.

### CryoET Data Processing

The Spike-DPP4 complex was solved with C1 symmetry using PEET (v1.18.0) software to perform wedge-masked difference principal components analysis (WMD PCA) classification and to assess cross-linking heterogeneity.^62,63^ Dose-fractionated frames were motion-corrected using IMOD (v5.1.1) alignframes and tilt-series stacks were aligned using gold fiducial markers in IMOD/etomo with manual curation.^58,73^ Defocus was determined using CTFPlotter,^59^ the fiducials were erased, and dose-weighting was applied. Tomograms binned by 4 (5.384 Å/px) were generated with 3D CTF correction using weighted back projection for subtomogram averaging.

For particle picking and visualization, tomograms binned by 6 reconstructed with even/odd frames were generated in IMOD and used to train a DeepDeWedge model for denoising/missing wedge correction.^61^ Individual particles were examined in these tomograms (both 4 °C and 37 °C samples) by 2D images using IMOD and 3D surfaces using ChimeraX (v1.9).^64,65^ Number of prefusion MERS-CoV Spike were counted and compare with previous SARS-CoV-2 Spike dataset using Mann-Whitney U tests. Spike-DPP4 complexes were picked (3498 particles) manually by 2-point picking at the base of the Spikes and RBD-DPP4 interface. Initial particle orientations were then determined using PEET program stalkInit.^63^

Subtomogram averaging was performed using PEET (v1.18.0).^62,63^ An initial model was generated at 36 Å resolution before randomly splitting the data into two independent halves for gold-standard refinement. Cross-correlation score histograms showing bimodal peaks were used to set thresholds to remove mis-picked/poor quality particles. Rejected particles produced substantially noisier averages of weaker density (while retaining the overall same structure) compared to equal-sized random subsets of retained particles upon reconstruction. Duplicate particle removal was enabled throughout refinement. Resolution was assessed by Fourier Shell Correlation using RELION (v5.0.1, 2495 final particles).^69^

To assess heterogeneity/Spike crosslinking, a mask was drawn using IMOD program imodmop on the weak density resembling cross-linked Spikes. WMD PCA classification was performed using PEET.^62^ Particle subclasses were then visualized in ChimeraX (v1.9) using the morph feature.^64,65^

For the Spike-DPP4 complex solved with the Warp-RELION-M pipeline, dose-fractionated frames from the samples incubated at 4 °C were processed using WarpTools (v2.0.0) for motion correction, dose-weighting, and CTF estimation.^67,74^ Frames were split into even/odd pairs for downstream denoising and missing wedge correction. Coarse tilt series alignments were performed by patch tracking with the WarpTools IMOD/etomo wrapper, followed by refinement using MissAlignment (v0.2.0) over eight iterations.^66^ Even/odd tomograms binned by 8 (pixel size 10.768 Å/px) were generated to train a DeepDeWedge model for denoising and missing wedge correction.^61^ As above, particles were manually picked by 2-point picking at the base of the Spikes and RBD-DPP4 interface. Initial particle orientations were then determined using PEET program stalkInit and converted into RELION coordinates/euler angles using the PEET program to RelionCoords.^63^

For subtomogram averaging, particles binned by 4 (5.384 Å/px) were extracted using WarpTools and refined in RELION-5 (v5.0.1).^69^ An initial reference was generated by simple reconstruction of the particles using the starting orientations defined by stalkInit. 3D classification was performed using this reference and a spherical mask to generate an initial model. The initial model was used as a reference for gold-standard refinement with C1 symmetry and a starting resolution of 40 Å, using all particles with their original StalkInit starting orientations. The membrane density was masked out for refinement. Spike-DPP4 complexes were then re-centered along the C3 symmetry axis and re-extracted at bin2 (2.692 Å/px). One additional round of refinement was performed before separate refinement of maps with C1 and C3 symmetry imposed. Maps with both C1 and C3 symmetry were imported into M.^68^ Particles comprising the C3 symmetric map underwent particle pose and image-warp refinement with a 3×3 grid (3 iterations). Subsequently, the particles for the C1 symmetric map were refined for particle pose (3 iterations), retaining the image-warp parameters from the C3 refinement.

Spike RBD-bound DPP4 particles binned by 2 (2.692 Å/px) were then extracted (3 particles per Spike: 8811 DPP4-RBD complexes from 2937 trimeric Spike-DPP4 complexes) using positions defined from the C1 map. Duplicate particles were removed before any initial alignment (1078 particles) and a starting reference was generated from simple reconstruction without alignment. Gold-standard refinement was performed in RELION using a 40 Å starting resolution. A second round of duplicate particle removal was performed (234 particles) before running 3D classification without alignment using a mask focused on the second RBD position with weak density. This resulted in two classes comprised of a 1 RBD-bound DPP4 complex (5268 particles) and a 2 RBD bound DPP4 complex (2231 particles). Both sets of particles were reconstructed and refined separately in RELION using a 40 Å starting resolution. Resolution was assessed by Fourier Shell Correlation using RELION. Because of the difference in tilt-axis definition between Warp and IMOD/etomo during initial tilt series alignment, Warp tomograms were reconstructed with flipped handedness, and therefore final cryoET density maps were flipped on the Z axis using ChimeraX post-averaging.^75^

### Virus-cell infection and reverse-infection assays with a Gaussia Luciferase Reporter

For MERS-CoV Spike_VLP_ infection assays, Spike_VLPs_ were generated by PEI transfection of 7 µg of HIV Gag Pol pCMV R8.2, 2 µg of HIV inGluc, and 1 µg of MERS-CoV dc16 Spike and/or empty pcDNA3.1 plasmids into 70-90 % confluent 10 cm dishes of HEK293T/17 cells. Two-days post-transfection, VLPs were collected, filtered with a 0.45 µm syringe filter and used fresh in the assay. DPP4 target cells were generated by PEI transfection of 0.25 µg of DPP4 plasmid or empty pcDNA3.1, and 0.25 µg of TMPRSS2 or empty pDCNA plasmids into a 70-90 % confluent 24 well plate of HEK293T/17 cells. One day post-transfection, target cells were resuspended in fresh DMEM complete medium, filtered using a 100 µm cell strainer, and plated in a 96 well flat-bottom plate (10^4^ cells in 100 µl). Spike_VLP_ viral supernatant (100 µl) was added to the cells, and the virus-cell mixture was incubated at 37 °C for two days.

For DPP4_VLP_ “reverse-infection” assays, DPP4_VLPs_ were generated by PEI transfection of 6 µg of MLV Gag Pol, 2 µg of MLV inGluc, 2 µg of DPP4 and/or empty pcDNA3.1 plasmid, and 2 µg of TMPRSS2 and/or empty pcDNA3.1 plasmid into 70-90 % confluent 10 cm dishes of HEK293T/17 cells. Two-days post-transfection, VLPs were collected, filtered with a 0.45 µm syringe filter and used fresh in the assay. MERS-CoV Spike target cells were generated by PEI transfection of 0.2 µg MERS-CoV dc16 Spike or empty pcDNA3.1, 0.1 µg eGFP plasmid, and 0.2 µg empty pcDNA3.1 plasmids into a 70-90 % confluent 24 well plate of HEK293T/17 cells. One day post-transfection, target cells were resuspended in fresh DMEM complete medium, filtered using a 100 µm cell strainer, and plated in a 96 well flat-bottom plate (10^4^ cells in 100 µl). DPP4_VLP_ viral supernatant (100 µl) was added to the cells, and the virus-cell mixture was incubated at 37 °C for two days.

For both Spike_VLP_ infection and DPP4_VLP_ reverse-infection assays, 100 μl of assay supernatant was mixed with 30 μl of Gaussia Luciferase substrate (# 16160) in a white 96 well plate, incubated at room temperature for 5 min, and read for luminescence on a Glomax® GM3500 Explorer multimode microplate reader (Promega).

### Virus-cell fusion assays

MERS-CoV Spike_VLPs_ were generated by transfection of 2 µg MERS-CoV Spike dc16, 2 µg CypA-HiBiT, and 6 µg of HIV Gag Pol R8.2 plasmids into 10 cm dishes of 70-90 % confluent HEK293T/17 cells. Viral supernatants were collected 2 days post-transfection, filtered with a 0.45 µm syringe filter, underlayed with a 15 % sucrose/PBS cushion, and pelleted by ultracentrifugation for 2 h at 27,000 rpm, 4 °C in an SW41 rotor. Viral pellets were resuspended at 8-fold concentration in CO_2_ independent medium with 10 % fetal bovine serum and directly used on the day of the assay. Concentrated viral supernatant (50 µl) was plated in a white 96 well plate and kept on ice in a 4 °C cold room.

DPP4 target cells were generated by transfection of HEK293T/17 cells in a 24 well plate with 0.1 µg eGFP, 0.1 µg PH-LgBiT, 0.1 µg of TMPRSS2, varying amounts of DPP4, DPP4 SI-F713A, or DPP4(A14P, F713A), and empty pcDNA3.1 plasmids to bring the total transfection amount to 0.5 µg/well. One day post transfection, target cells were resuspended at 10^6^ cells/ml in CO_2_−independent media, passed through a cell strainer, and treated with Nano-Glo® Endurazine Live Cell Substrate™ (Promega Inc, WI, USA #N2571) and DrkBiT peptide (Promega Inc, WI, USA #CS3002A01) for 2 h at 37 °C.

Target cells were chilled and subsequently added to the virus in the cold room, using pre-chilled pipettes and pipette tips (10^5^ cells/well, total assay volume 150 µl). The virus-cell mixture was incubated on ice in the cold room for 20 min, covered with a Breathe-Easy® sealing membrane (Sigma-Aldrich, Merck KGaA, Darmstadt, Germany #Z3800), and measured for luminescence over time at 37 °C in a Glomax® GM3500 Explorer multimode microplate reader (Promega Inc, WI, USA). The assays were performed with 3 technical replicates. Biological replicates were defined as independent experiments performed on different days with fresh virus and target cell preparations. Target cells were assessed for DPP4 expression by flow cytometry in parallel on the day of the assay for each experiment (see Flow Cytometry section for details). Fusion kinetics data was analyzed in GraphPad Prism v10.5.0 and using custom python script to fit a four-parameter logistic function. Fusion kinetic traces were baseline corrected by subtracting the mean of the first five readings. Values were averaged between the three technical replicates and are reported as the mean ± SD. A repeated measure one-way ANOVA with Geisser-Greenhouse correction followed by Tukey’s multiple comparisons test was used to compare t_1/2_ values between WT DPP4 and DPP4 mutants (*p < 0.05, **p < 0.01, ns = non-significant).

### Flow Cytometry

Target cells used for the virus-cell fusion assay (see above) were assessed the same day for DPP4 expression by flow cytometry. DPP4-expressing cells (0.5-1×10^6^ cells) were resuspended in 1x PBS with 1 % Fetal Bovine Serum (FACS Buffer), passed through a cell strainer, pelleted, and stained on ice for 30 min in 100 µl with either 2.5 µg/ml APC anti-human CD26 Antibody (BioLegend, #302710) or 5 µg/ml MERS RBD-MouseFc protein. Cells were washed in FACS buffer and stained on ice for 30 min with either secondary donkey anti-goat AF647 (1:1000 dilution in FACS Buffer) or secondary goat anti-mouse AF647 (1:1000 dilution in FACS Buffer). Cells were then washed and fixed in 2 % paraformaldehyde/PBS before measuring on a BD Accuri^TM^ C6 flow cytometer. DPP4 expression was assessed by the AF647 fluorescence (gMFI) of singlet GFP^+^ cells, over control cells lacking DPP4 plasmid. Data was analyzed in FlowJo v10.8.2.

### Blue Native PAGE, SDS-PAGE, and Western Blots

HEK293T/17 cells were transfected with 0.5 µg of DPP4 plasmids in a 24 well plate and incubated at 37 °C for two days. The NativePAGE™ Sample Prep Kit, Cathode Buffer Additive, NativeMark™ Unstained Protein Standard, and 4-16 % gels were used to prepare cell lysates and run Blue-Native PAGE (Invitrogen, Thermo Fisher Scientific #BN2008, #BN2002, #LC0725, #BN1002BOX). Cells were washed in PBS and resuspended on ice in 100 µl of non-reducing sample buffer (DDI water with protease inhibitor tablet (Roche #11683617001), 4X NativePAGE^TM^ Sample Buffer, and 1 % n-dodecyl-β-D-maltoside (DDM)). Samples were left at room temperature for 2-3 minutes, pipetted up-and-down several times, and then centrifuged at 20,000 × *g* for 30 min at 4 °C. The supernatant was collected and treated with 2 μl of benzonase (25kU/µl) at room temperature for 30 min. Samples were centrifuged again at 20,000 × *g* for 30 min at 4 °C, and the supernatant was snap-frozen in a dry ice/ethanol bath and stored at –80 °C. For the Blue Native PAGE gel, 1 µl of Coomassie G-250 sample additive was added to 20 µl of sample. Samples (5 µl/well) were run in a 4 °C cold room on a 4-16 % gel first with Dark Blue Cathode buffer in the inner chamber at 150 V for 30 min before replacing with Light Blue Cathode buffer and running for another 60-80 min at 250 V.

Proteins were transferred to a PVDF membrane. The membrane was next briefly rinsed in 100 % methanol to remove residual Coomassie, and Ponceau S staining was used to visualize and mark the unstained protein ladder with a ballpoint pen. The membrane was then blocked in TBS-T 5 % milk for 30 min at room temperature before staining with primary rabbit anti-DPP4 (Cell Signaling Technology #67138) in 3 % bovine serum albumin (BSA) overnight at 4 °C. The membrane was then washed in TBS-T and stained with secondary HRP-conjugated anti-rabbit antibody (WestVision Peroxidase Polymer, Anti-Rabbit IgG, #WB-1000-.8) in 5 % milk for 30 min at room temperature before washing and developing with SuperSignal™ Western Blot Substrate (Thermo Fisher Scientific).

For reducing/non-reducing SDS-PAGE, NuPAGE buffer +/− 5 % β-mercaptoethanol (β-ME) was added to the same cell-lysates from the Native PAGE preparations. Samples with βME were heated at 70 °C for 10 min, and samples without βME were kept on ice. Samples were run on a NuPAGE^TM^ 3-8 % gel (Invitrogen, Thermo Fisher Scientific, #EA0375PK2) in Tris-Acetate-SDS buffer in an ice bath before transferring to a PVDF membrane. After cutting of the membrane, staining was performed as described above with either primary rabbit anti-DPP4 antibody (Cell Signaling Technology #67138), or primary rabbit anti-actin antibody (Cell Signaling Technology, #4967), followed by HRP-conjugated secondary anti-rabbit antibody (WestVision Peroxidase Polymer, Anti-Rabbit IgG, #WB-1000-.8). Western blots were imaged on an Image Quant 800 and analyzed in ImageJ (v1.54p).

### Expression and purification of MERS-CoV RBD-mFc protein

To generate the recombinant MERS-CoV Spike receptor-binding domain (RBD; residues 368–588) fused to a C-terminal mouse Fc (mFc) tag, Expi293F suspension cells were transiently transfected using the Expi293 Expression System (Thermo Fisher Scientific) according to the manufacturer’s instructions. Cells were cultured in 125 mL shaker flasks until they reached a density of 2.5 × 10⁶ viable cells/mL in a total culture volume of 45 mL, at which point 45 µg of MERS-CoV RBD-mFc plasmid DNA was introduced using the ExpiFectamine 293 Transfection Kit. ExpiFectamine 293 Enhancers 1 and 2 were added at 20 h post-transfection (hpt). Cells were maintained for 4 days at 37 °C under 8 % CO₂ with orbital shaking at 125 rpm to allow protein expression and secretion. The culture supernatant was clarified by centrifugation at 2,000 rpm for 2 min and transferred into a sterile 50 mL conical tube. The clarified supernatant was subsequently mixed with Protein A agarose resin (GoldBio) pre-equilibrated with 1× PBS and incubated at room temperature for 2 h with gentle rocking to facilitate binding of the Fc-tagged recombinant protein. Following transfer to a gravity-flow column (Bio-Rad), the resin was thoroughly washed with 1× PBS. The MERS-CoV RBD-mFc protein was eluted using 100 mM glycine (pH 3.2) and 5 M NaCl. The eluate was immediately neutralized with 100 mM Tris-HCl (pH 8.0) and stored at –80°C until further use. Protein purity and apparent molecular weight were assessed by SDS-PAGE followed by Coomassie Blue staining and visualization using the ChemiDoc Imaging System (Bio-Rad).

## Figure Legends

**Figure S1.**
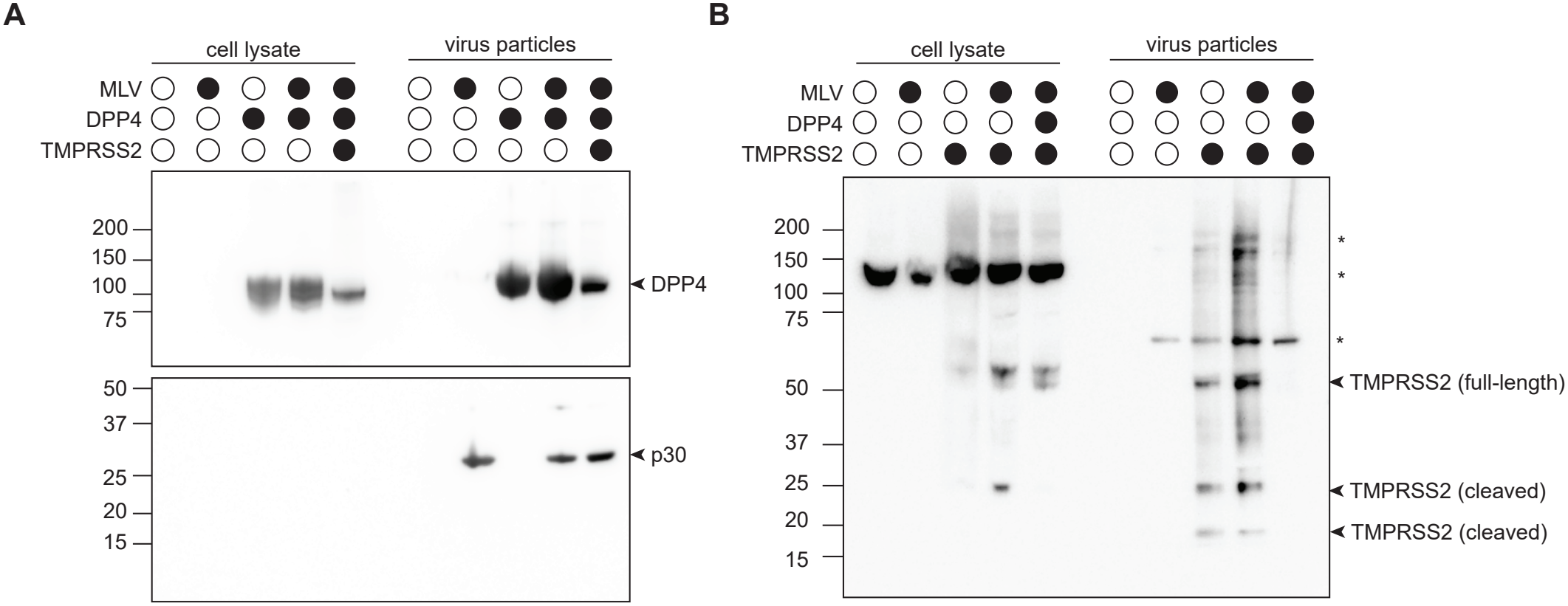
Incorporation of DPP4 and TMPRSS2 into viral particles. Western blot analysis of expression and incorporation of DPP4 (A) and TMPRSS2 (B) into exosomes and Murine leukemia virus (MLV). Co-expression of DPP4 prevented TMPRSS2 co-packaging into MLV. Virus particles were produced in HEK293T/17 cells. Loaded virus samples were concentrated 100x and stained for DPP4, TMPRSS2 and MLV capsid protein p30.

**Figure S2.**
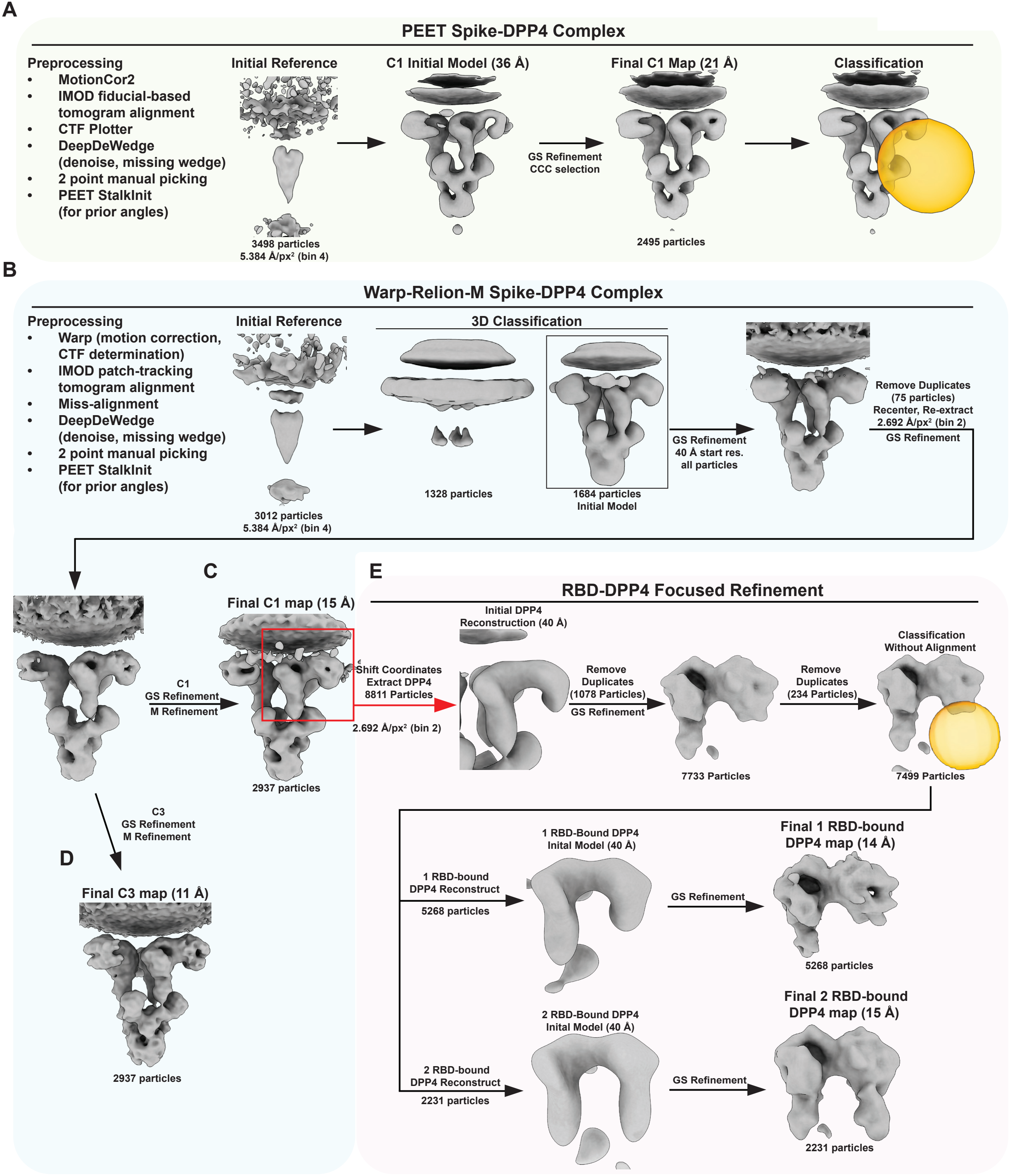
Subtomogram averaging workflow. (A) Workflow for averaging of the Spike-DPP4 complex with PEET. Initial orientations were defined using manual 2-point picking at the base and top of the Spike-DPP4 complexes and used to generate an initial reference (3498 initial particles). An initial C1 model was generated with strong low-pass filtering and binning before splitting maps into independent halves for gold-standard (GS) refinement. A mask was drawn as indicated by the yellow sphere for focused classification of cross-linked Spikes. (B) Workflow for averaging of Spike-DPP4 complexes using Warp-RELION-M. Preprocessing was performed with WarpTools (motion correction, CTF estimation), IMOD, and MissAlignment (for tilt series alignment), while the initial reference was generated similarly to (A) with StalkInit, using tomograms from the sample incubated at 4°C prior to plunge freezing (3012 initial particles). An initial model generated through 3D classification with alignment was low-passed filtered, binned and split into independent halves for GS refinement. (C,D) Fourier Shell Correlations (FSCs) were calculated for the cryoET density maps with C1 (C) and C3 (D) symmetry. (E) Refinement of RBD-bound DPP4 was performed on re-extracted DPP4 sub-particles from the C1 average Spike-DPP4 map. An initial model generated from simple reconstruction using the prior angles and positions was low-pass filtered and split into independent halves for GS refinement with two rounds of duplicate removal. Focused classification (focus mask indicated by the yellow sphere) was performed on the DPP4 protomer with weak RBD density. Separated 1-RBD bound and 2-RBD bound DPP4 states were low-pass filtered and split into independent halves for GS refinement. FSCs were calculated for both final density maps.

**Figure S3.**
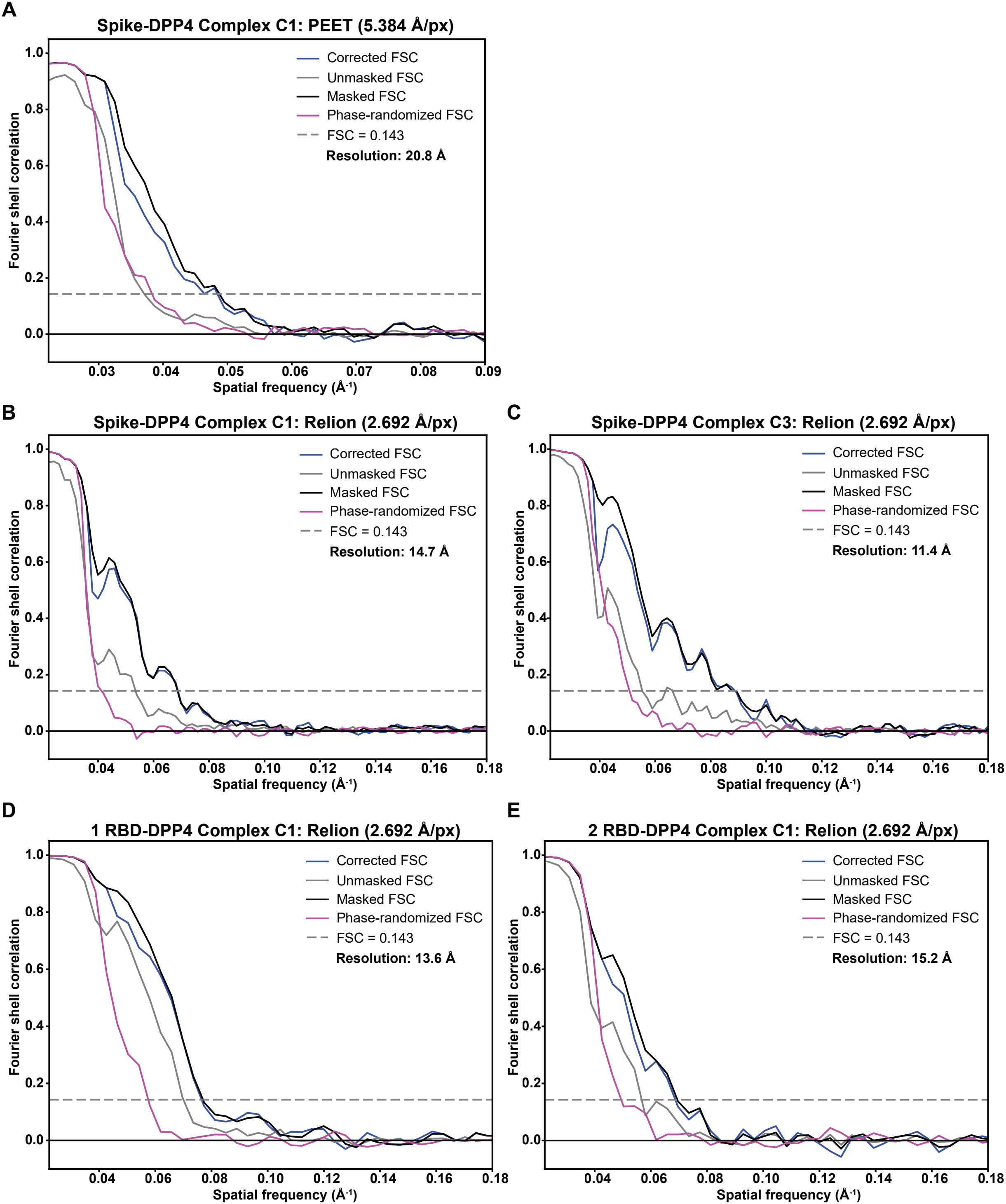
Fourier shell correlation curves for MERS-CoV Spike and DPP4 structures. (A-E) Shown are the FSC curves for the (A) Spike-DPP4 complex (C1 symmetry, PEET workflow), (B) Spike-DPP4 complex (C1 symmetry, Warp-RELION-M workflow), (C) Spike-DPP4 complex (C3 symmetry, Warp-RELION-M workflow), (D) 1-RBD bound DPP4 complex (C1 symmetry, Warp-RELION-M workflow) and (E) 2-RBD bound DPP4 complex (C1 symmetry, Warp-RELION-M workflow). Resolutions were calculated in RELION and reported based on the 0.143 threshold.

**Figure S4.**
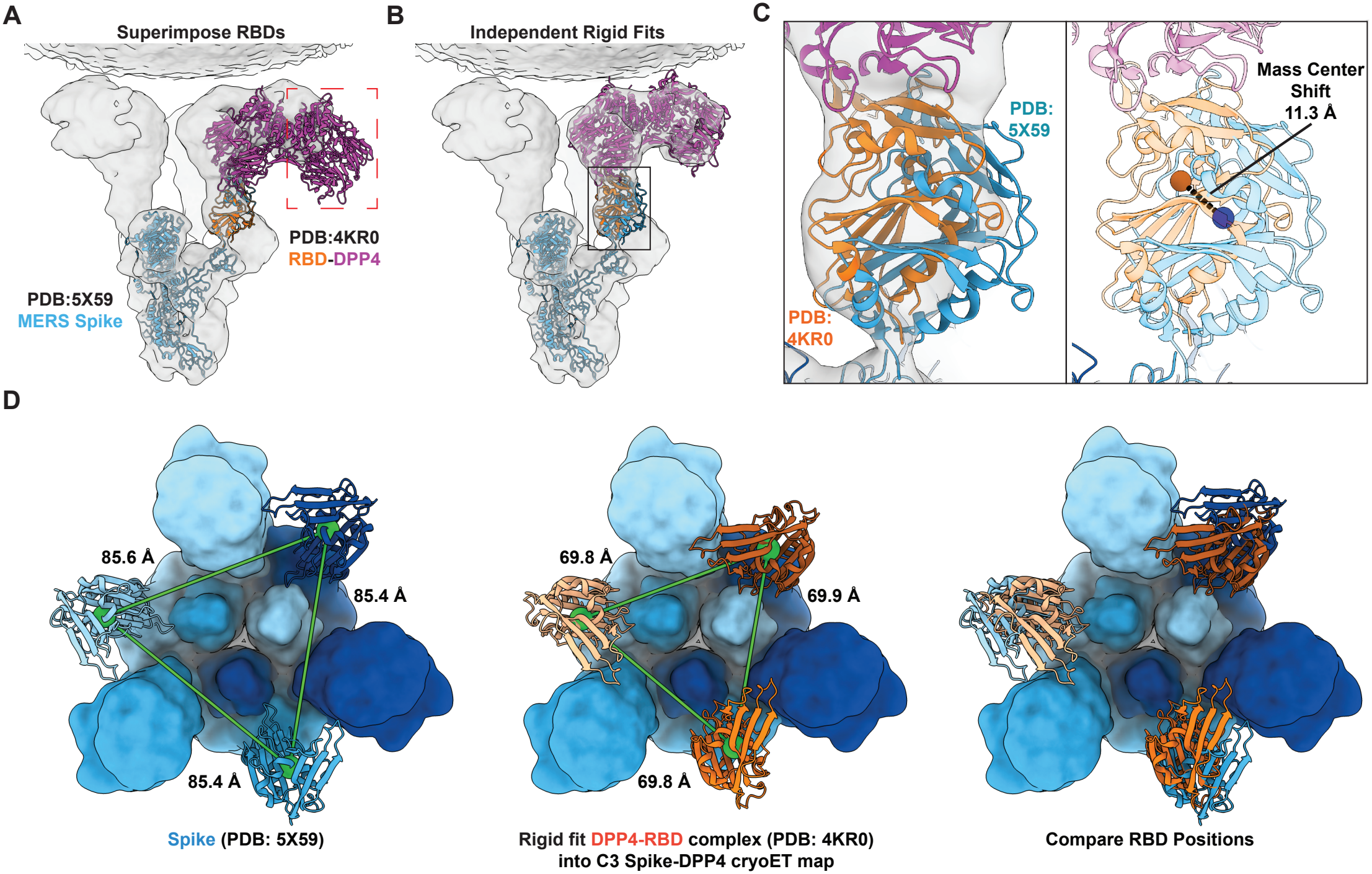
The Spike-DPP4 complex in membranes exhibits a narrower opening of the 3-RBDs. (A) The 3 RBD-up MERS-CoV Spike (PDB:5X59) was rigid fit into the C3 Spike-DPP4 complex cryoET density map before superimposing the RBD of the DPP4-RBD complex (PDB: 4KR0).^12,41^ The disagreement of the DPP4 position with the cryoET density is indicated by the red dashed box. (B) The two models in (A) were rigid fit into the cryoET density map independently. (C) A zoomed-in view of the RBDs with the density map are shown (left) and the distance between the RBD centers of mass for indicated models is shown (right). (D) The distances between mass centers of RBDs from the models rigid fit into the cryoET structure are shown. For the RBD-DPP4 complex (PDB:4KR0, second panel), three models were docked into each protomer of the cryoET density.

**Figure S5.**
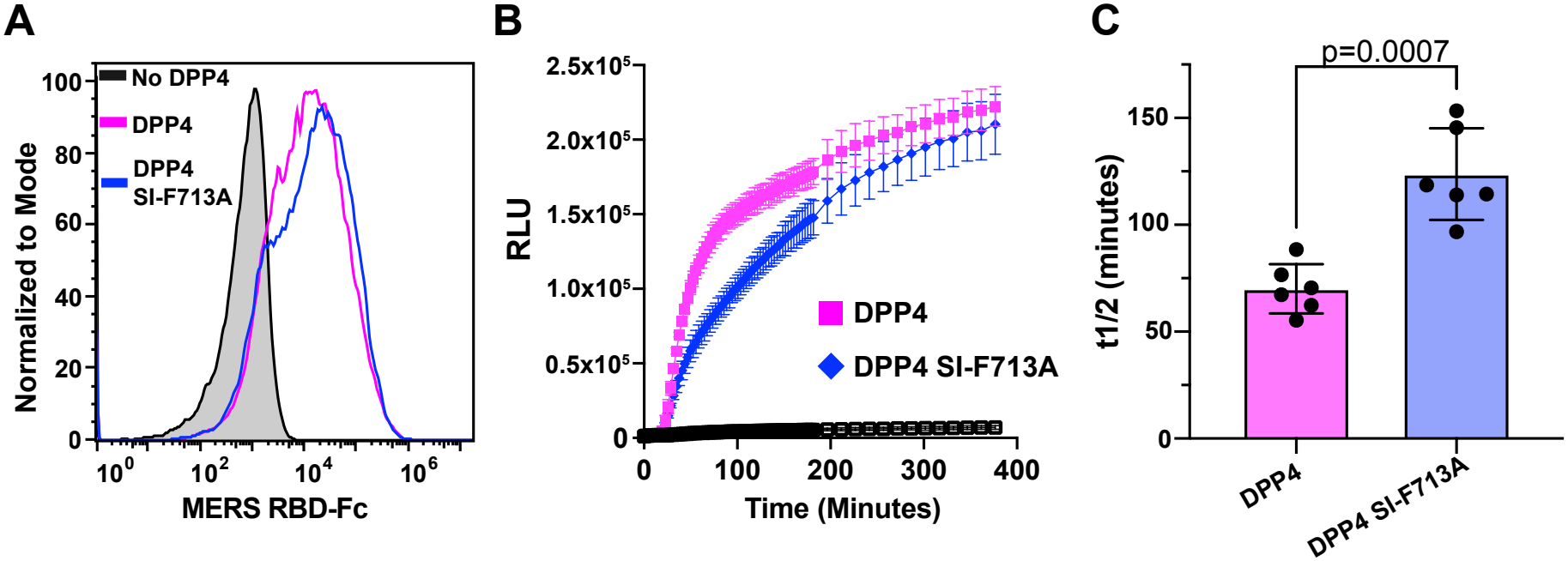
DPP4 cell surface staining with a MERS RBD-Fc construct and parallel virus-cell entry kinetics. HEK293T/17 cells were transfected with plasmids encoding DPP4, DPP4 SI-F713A, or empty vector, along with GFP, PH-LgBiT, and TMPRSS2. (A) Cells were analyzed for cell surface expression using mouse MERS RBD-Fc protein, followed by an anti-mouse AF647 conjugated antibody. One representative experiment is shown from 6 biological replicates. (B) The same cells in (A) were used in a split-nanoluciferase virus-cell entry kinetics assay using pseudotyped MERS-CoV Spike – HIV-1 particles labeled with CypA-HiBiT. One representative experiment is shown from 6 biological replicates, and error bars represent the standard deviation from triplicate wells (technical replicates). (C) t_1/2_ values for virus entry kinetics were calculated from the 6 biological replicates and compared using a two-tailed Welch’s t-test (DPP4 mean = 70.1 min, S.D. = 11.5; DPP4 SI-F713A mean = 123.8 min, S.D. = 21.4; ***p=0.0007).

**Figure S6.**
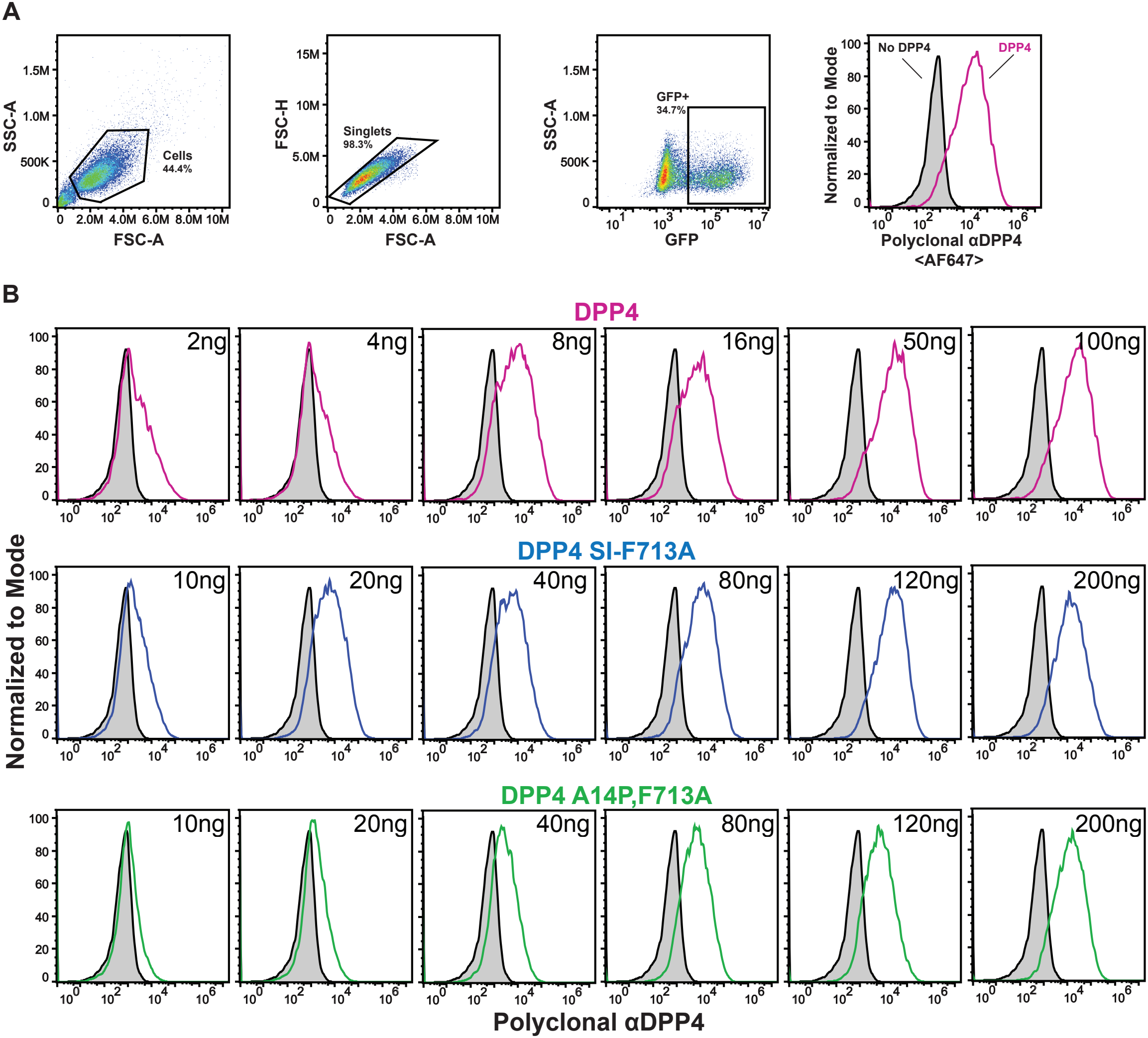
Gating and histograms for assessing DPP4 cell surface expression. Representative gating and histograms for assessing DPP4 cell surface expression. (A) HEK293T/17 cells were transfected with indicated amounts of DPP4 plasmids along with a GFP plasmid, TMPRSS2, and PH-LgBiT. Staining was performed with a primary goat polyclonal anti-DPP4 followed by a secondary AF647 conjugated donkey anti-goat. DPP4 expression was assessed by AF647 after gating on singlet GFP^+^ cells. (B) Histograms are shown for transfected cells with indicated amounts of DPP4 plasmid. Representative data is shown from at least two independent experiments.

**Video S1: DPP4 cross-linking of MERS-CoV Spikes assessed by WMD-PCA classification.** The PEET C1 average structure was classified using PEET with the indicated focus mask (orange). Volume morphing between the average density map and four subclasses was performed in ChimeraX. MERS-CoV Spike: cyan, DPP4 receptor: magenta.

